# Near-Infrared-Activated Nanoparticles for Spatially Controlled Brain Drug Delivery

**DOI:** 10.64898/2026.12.25.776752

**Authors:** David Shaul, Amani Zoabi, Daniel Chachashvili, Moriyah Blau, Or Appelbaum, Gracia Safdie, Katherine Margulis, Dana Ekstein, Zvi Yaari

## Abstract

Achieving spatially selective drug delivery to the brain remains challenging, as conventional systemic administration leads to widespread drug exposure, whereas many nanomedicine strategies rely on transporting nanoparticles across the blood–brain barrier (BBB). Here, we develop a near-infrared (NIR)-responsive nanoplatform that enables localized brain drug delivery through remote activation of systemically circulating nanoparticles. The platform integrates propofol, indocyanine green (ICG), and perfluoropentane (PFP) within PEG–PLGA nanoparticles, combining photothermal energy conversion with phase-change-mediated drug release. NIR irradiation promotes nanoparticle destabilization and power-dependent propofol release, reaching 49% within one minute at 300 mW. Following intravenous administration in mice, focal transcranial irradiation over the motor cortex induced rapid, reversible, and lateralized motor suppression, specifically when propofol-loaded nanoparticles and NIR irradiation were combined. This effect was achieved using an approximately 80-fold lower systemic propofol dose than that required for free-drug administration under the same experimental conditions. Desorption electrospray ionization mass spectrometry imaging (DESI-MSI) revealed a 3.8-fold higher propofol signal in the irradiated cortical region than in the contralateral region. Biodistribution analysis further demonstrated predominant hepatic accumulation of nanoparticles and negligible brain retention. Together, these findings demonstrate that remotely activated circulating nanoparticles can produce spatially selective drug exposure and localized pharmacological effects without requiring substantial nanocarrier accumulation within the target tissue. This strategy establishes a promising approach for noninvasive, externally controlled brain drug delivery and highlights the potential of light-responsive nanomaterials for spatially controlled pharmacological interventions.

**TOC:** 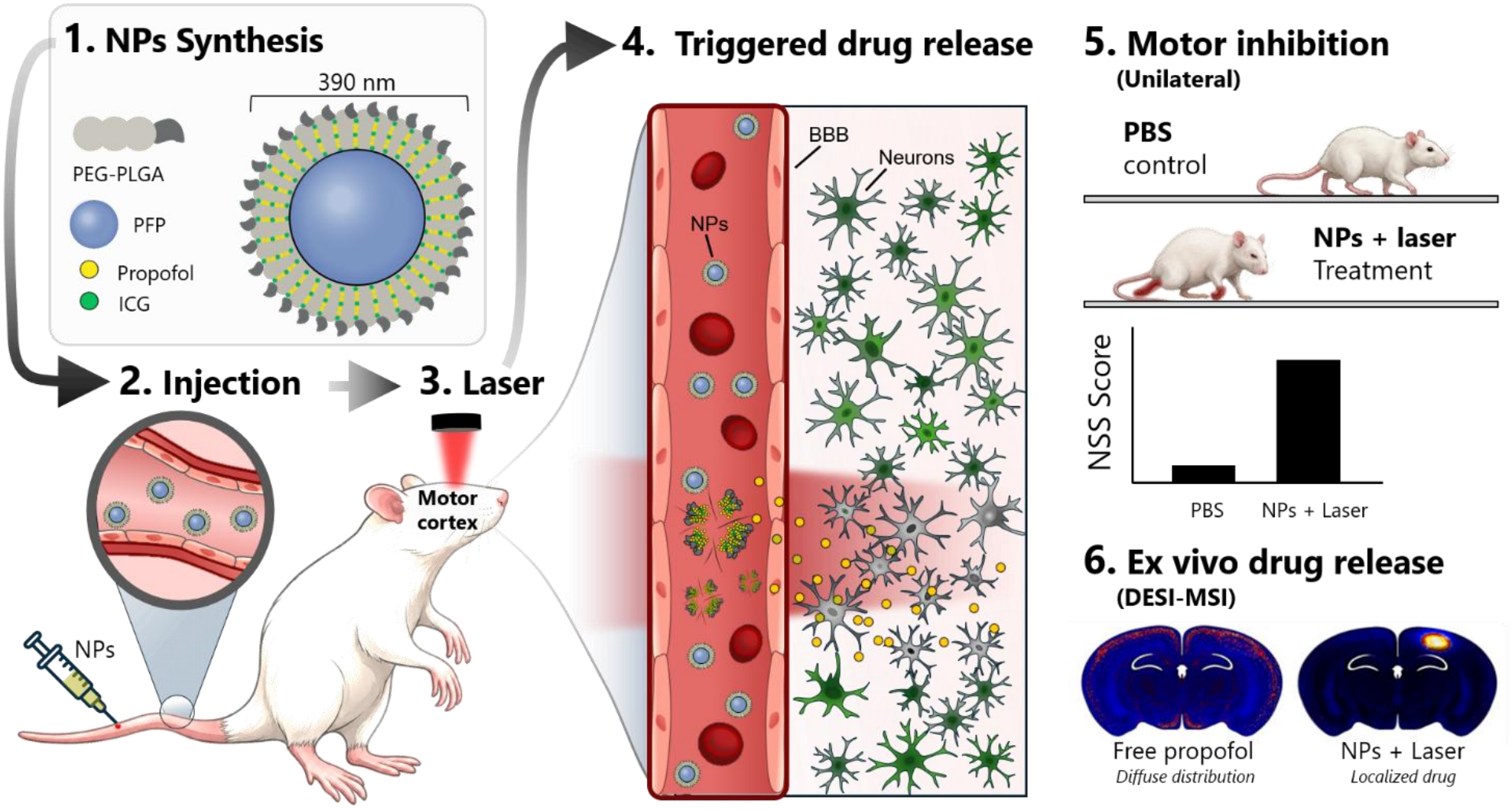

**NIR Laser-triggered intravascular drug release from nanoparticles for localized propofol release in the motor cortex.** This figure flowchart illustrates the process of **(1)** Nanoparticle synthesis of PEG-PLGA nanoparticles with a perfluoropentane (PFP) core, indocyanine green (ICG) as a photothermal agent, and propofol as the drug cargo. **(2)** Systemic intravenous injection of the NPs into the mouse tail vein. **(3)** Targeted transcranial NIR laser irradiation over the motor cortex. **(4)** Illustration of the propofol release from the nanoparticles to the brain parenchyma: NIR irradiation triggers intravascular drug release that crosses the blood-brain barrier (BBB) and deactivates nearby neurons (gray) due to the presence of propofol while sparing active surrounding neurons (green). **(5)** Illustration of the *in vivo* effect of treated mice (NP + laser) that exhibit transient unilateral motor inhibition (dragging contralateral limb, marked in red), confirmed by a significantly increased Neurological Severity Score (NSS) compared to PBS controls. **(6)** Illustration of the *ex vivo* validation of drug release using DESI-MSI that confirms the specific spatial localization of propofol in the targeted brain region compared to free propofol injection, which shows diffuse drug distribution. Abbreviations: BBB, blood–brain barrier; ICG, indocyanine green; NP, nanoparticle; NSS, Neurological Severity Score; PEG-PLGA, poly(ethylene glycol)–poly(lactic-co-glycolic acid); PFP, perfluoropentane; DESI-MSI, desorption electrospray ionization mass spectrometry imaging.

**Highlights:**

- Circulating nanocarriers enable spatially controlled brain drug delivery.
- Light-triggered delivery avoids substantial nanoparticle accumulation in the brain.
- Transcranial activation produces reversible, localized motor effects in mice.
- Motor effects are achieved at an 80-fold lower dose than free propofol.

## Introduction

Neurological disorders represent a major and growing global health burden, yet pharmacological treatment of the brain remains constrained by the limited spatial selectivity of conventional drug administration and by the blood–brain barrier (BBB).[1, 2] Systemically administered therapeutics must often be given at sufficiently high doses to achieve effective concentrations in the central nervous system, exposing peripheral tissues to the same compounds and increasing the likelihood of dose-limiting adverse effects. This challenge is particularly relevant for potent neuroactive drugs, for which relatively small changes in local concentration can substantially affect neuronal activity. More direct approaches, including intrathecal or intracerebroventricular administration, can circumvent some of these limitations but require invasive procedures, whereas alternative routes, such as intranasal delivery, remain constrained by drug properties, dosing capacity, and delivery efficiency.[3, 4] Consequently, strategies that can control not only when a drug is administered but also where it becomes pharmacologically active remain highly desirable.

Nanoparticle-based drug-delivery systems offer opportunities to address several of these challenges by protecting therapeutic cargo, modifying pharmacokinetics, and enabling controlled or stimuli-responsive release.[5–9] In the context of brain delivery, most nanocarrier strategies are designed to cross, bypass, or interact with the BBB and subsequently accumulate within the target tissue. Although such approaches can increase local drug exposure, the spatial distribution of pharmacological activity remains largely coupled to the biodistribution and tissue accumulation of the carrier itself. Furthermore, the retention of engineered nanomaterials within neural tissue introduces additional considerations regarding clearance, persistence, and biocompatibility. [10, 11] An alternative design principle would be to maintain the nanocarrier predominantly within the circulation while externally determining the anatomical site at which its drug payload is released. Such an approach could spatially separate nanocarrier biodistribution from the site of drug action, thereby providing a distinct route toward localized pharmacological control.

Externally triggered nanomedicine systems use physical stimuli such as light, heat, acoustic energy, or electromagnetic fields to impose spatial and temporal control over payload release. Among these modalities, near-infrared (NIR) light is particularly attractive because it can be applied with high spatial and temporal precision and penetrates tissue more efficiently than visible wavelengths.[12, 13] NIR-responsive nanoparticles have therefore been widely explored for photothermal therapy, imaging, and controlled drug delivery. Importantly, external optical activation provides a means of defining the release site independently of receptor expression or passive accumulation of the carrier. For neurological applications, this principle could be particularly useful for superficial or cortical targets, where transcranial illumination may provide sufficient energy to activate an appropriately designed photothermal nanocarrier. However, translating this concept into localized pharmacological modulation requires a nanoparticle system that remains stable in circulation, responds rapidly to optical stimulation, and releases sufficient drug to produce a measurable biological effect.

To address these requirements, we developed a nanoparticle platform composed of a biodegradable PEG–PLGA matrix incorporating indocyanine green (ICG), perfluoropentane (PFP), and the neuroactive small molecule propofol (Figure 1A). ICG is a clinically used NIR fluorophore with strong photothermal conversion properties,[14] while PEG- and PLGA-based materials are widely used in biomedical and pharmaceutical formulations. [15, 16] PFP is a volatile perfluorocarbon that has previously been evaluated in humans as a component of ultrasound contrast formulations.[17–19] In the present design, ICG converts 808-nm irradiation into localized heat, promoting a liquid-to-gas phase transition in PFP and destabilizing the nanoparticle structure, thereby enabling rapid payload release (Figure 1B).

**Figure 1.**
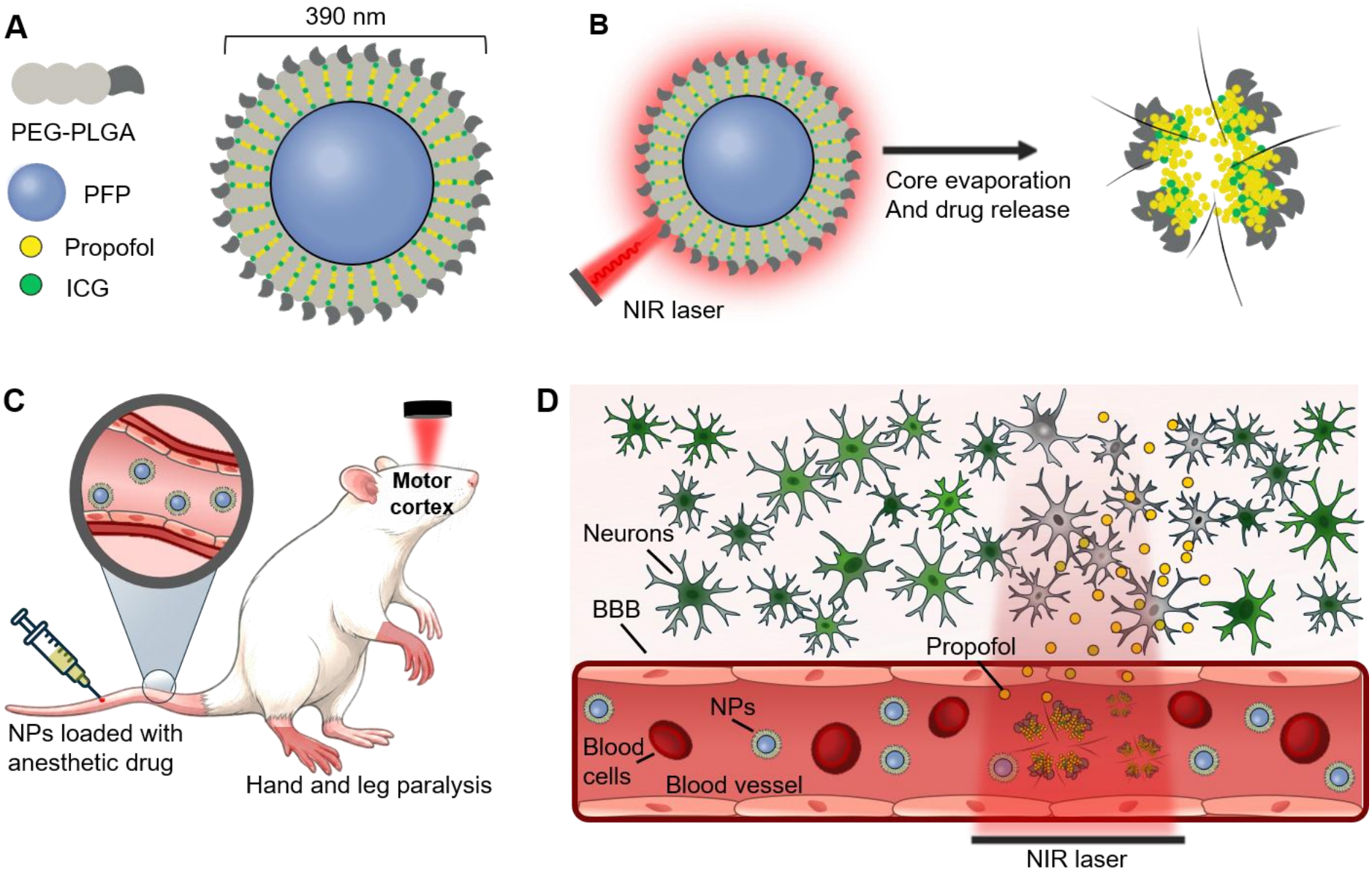
NIR-triggered intravascular drug release from circulating nanoparticles. **(A)** Schematic composition of the nanoparticles, comprising a PEG–PLGA matrix containing ICG and propofol with a PFP phase-change core. **(B)** NIR irradiation induces ICG-mediated photothermal heating and PFP phase transition, promoting nanoparticle destabilization and rapid drug release. **(C)** Following intravenous administration, focal transcranial NIR irradiation over the motor cortex triggers localized drug release and produces transient, lateralized motor suppression. **(D)** Proposed mechanism of intravascular NIR-triggered release: nanoparticles remain within the cerebral vasculature, while locally released propofol reaches adjacent neural tissue. BBB, blood–brain barrier; ICG, indocyanine green; NP, nanoparticle; PEG–PLGA, poly(ethylene glycol)–poly(lactic-co-glycolic acid); PFP, perfluoropentane.

Here, we characterize the physicochemical and stimulus-responsive properties of this nanoparticle system and evaluate its ability to generate spatially localized pharmacological activity *in vivo*. Using propofol as a model neuroactive payload, we demonstrate power-dependent NIR-triggered drug release *in vitro* and show that intravenous administration followed by focal transcranial irradiation of the motor cortex produces rapid, reversible, and lateralized motor suppression in mice (Figure 1C). Because the nanoparticles themselves are not designed to cross the BBB, the carrier functions as a circulating, externally actuated intravascular drug reservoir, whereas the released small-molecule payload can subsequently reach adjacent neural tissue (Figure 1D). Importantly, this localized functional effect was achieved using an approximately 80-fold lower systemic propofol dose than that required for free-drug administration in the same experimental paradigm, highlighting the potential of externally triggered release to reduce systemic drug exposure while preserving local pharmacological activity. Desorption electrospray ionization mass spectrometry imaging (DESI-MSI) further demonstrated enrichment of propofol in the irradiated brain region, while fluorescence biodistribution measurements showed rapid nanoparticle clearance and negligible nanoparticle retention in the brain. Together, these findings demonstrate that spatially selective drug exposure and reversible pharmacological activity can be achieved through external activation of circulating nanoparticles, without requiring substantial accumulation of the nanocarrier in the brain. This approach establishes a framework for controlled drug release in which the site of pharmacological action can be spatially decoupled from nanocarrier biodistribution.

## Results

### 1. In vitro characterization of the nanoparticles

NPs were prepared by solvent extraction, yielding a PEG–PLGA-based emulsion containing PFP, propofol, and ICG, which was then purified and extruded. The resulting particles were characterized for morphology, size distribution, and surface charge. Electron microscopy showed predominantly spherical particles with a core–shell-like morphology and dimensions in the several-hundred-nanometer range (Figure 2A). SEM imaging of partially disrupted particles further revealed an internal compartment consistent with encapsulation of the PFP-containing phase.

**Figure 2.**
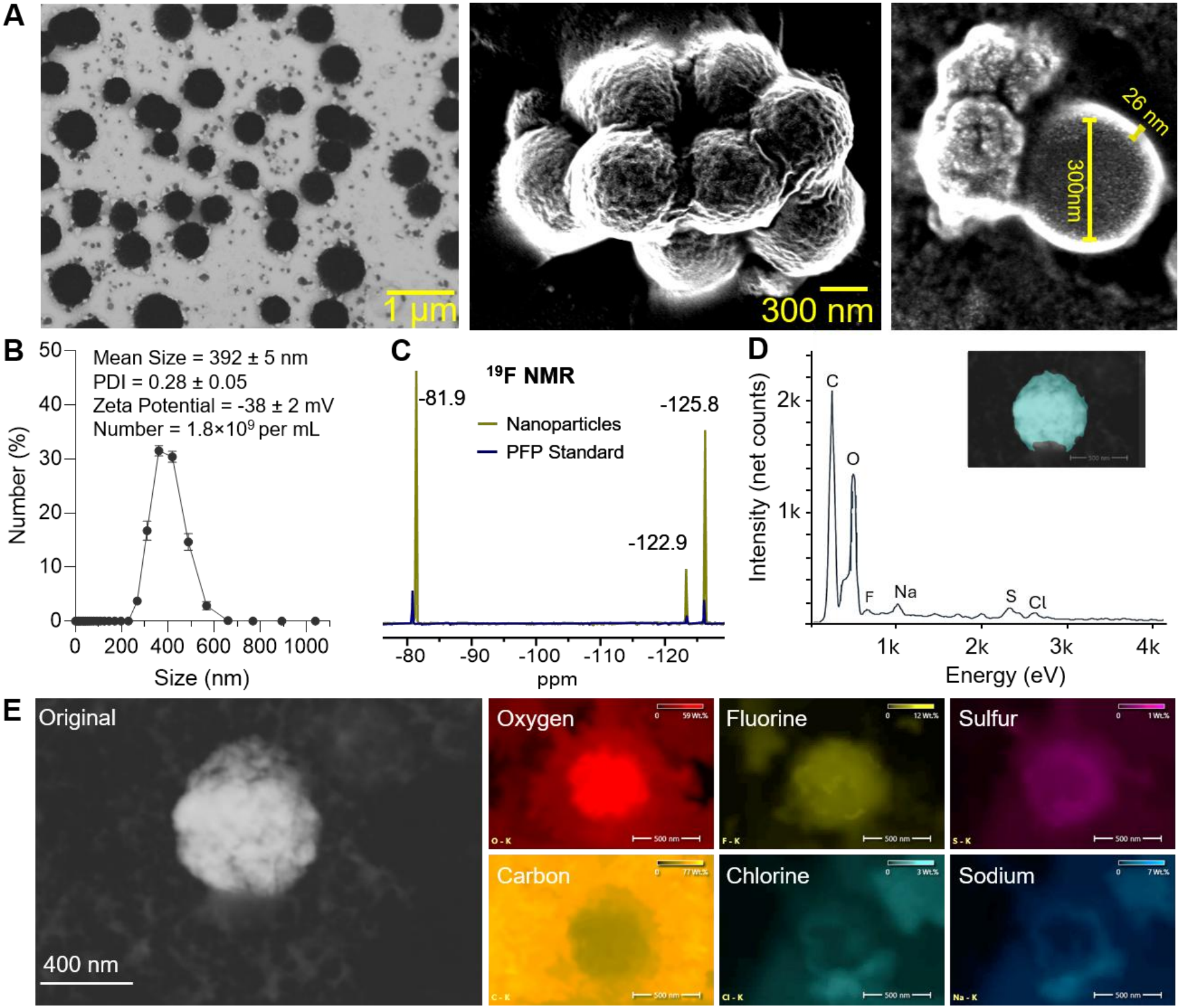
Characterization of NPs’ physical properties. **(A)** Representative TEM and SEM images showing the spherical, core–shell-like morphology of the nanoparticles and their dimensions in the several-hundred-nanometer range. The right SEM image shows a partially disrupted particle, revealing the internal compartment. **(B)** Hydrodynamic size distribution determined by DLS, together with mean particle diameter, PDI, zeta potential, and particle concentration; data presented as mean ± SD, n = 3. The top panel summarizes NPs size, PDI, zeta potential, and number of NPs/mL; data presented as mean ± SD, n = 3. **(C)** ^19^F NMR spectra of NPs compared to a standard containing the core material dissolved in CDCl₃. **(D)** Elemental mapping using EDS of the nanoparticles using SEM. **(E)** SEM images of elemental mapping using EDS for oxygen, carbon, fluorine, chlorine, sulfur, and sodium. Scale bars (white) indicate the size. TEM, transmission electron microscopy; SEM, scanning electron microscopy; EDS, energy-dispersive spectroscopy; DLS, dynamic light scattering; PDI, polydispersity index.

Particle size in aqueous suspension was quantitatively determined by dynamic light scattering (DLS) (Figure 2B). The nanoparticles exhibited a mean hydrodynamic diameter of 392 ± 5 nm, with a polydispersity index of 0.28 ± 0.05, indicating a moderately uniform particle population. The DLS profile showed a single dominant particle population centered around 400 nm. The particles displayed a negative zeta potential of −38.5 ± 2.4 mV, consistent with colloidal stability in aqueous suspension. Nanoparticle tracking analysis further indicated a particle concentration of approximately 1.8 × 10^9^ particles/ml (Figure S3).

To confirm the successful encapsulation of PFP, ^19^F NMR spectroscopy was performed on both the nanoparticle formulation (green line) and a PFP standard solution prepared in CDCl₃ (red line) at a concentration of 5 mg/mL (Figure 2C). The nanoparticle spectrum exhibited distinct fluorine resonances at −81.4 ppm, −123.3 ppm, and −126.2 ppm, with slight chemical shift deviations relative to the standard spectrum at −80.8 ppm, −123.4 ppm, and −126.1 ppm. These minor shifts are expected and are attributed to changes in the local chemical environment of PFP when encapsulated within the nanoparticle matrix versus when dissolved in an organic solvent. The presence of strong, well-defined ^19^F signals in the nanoparticle sample provides compelling evidence for successful PFP encapsulation. This is particularly significant given that PFP is practically insoluble in water, with a reported aqueous solubility of 0.46 mg/L,[20] suggesting that the observed signal originates from the encapsulated rather than the free phase.

Using the SEM microscope, we performed elemental mapping with energy-dispersive X-ray spectroscopy (EDS) to visualize the distribution of oxygen, carbon, fluorine, chlorine, sulfur, and sodium in the NPs. To minimize extraneous elements, the PBS buffer was replaced with 0.9% NaCl. Figure 2E shows the elemental distribution profiles in the nanoparticle region. The corresponding elemental maps are shown in Figure 2D, revealing a strong oxygen signal from the polymeric membrane, fluorine from PFP, and sulfur from ICG. Carbon signal analysis was ignored in the maps because it is inherent to the supporting grid. Chlorine and sodium signals were also detected, though mainly distributed outside the nanoparticle regions.

To enhance membrane integrity and drug retention in PLGA-based NPs, we added cholesterol to the formulation.[21] To determine the optimal cholesterol concentration and prevent aggregation, NPs were prepared with increasing cholesterol content ranging from 0% to 10% (w/w relative to polymer mass), and subsequently evaluated for free drug fraction (the non-encapsulated portion) and laser-triggered propofol release at 200 mW for 1 min (Figure 3A), which were measured with fluorescence of propofol (methods section). The free drug fraction decreased by 36% as cholesterol content increased, from 17 ± 4% in the 0% cholesterol group to 11 ± 4% at 10% cholesterol, although this trend did not reach statistical significance. In parallel, propofol released upon 200 mW laser irradiation increased with higher cholesterol content, reaching a maximum of 33 ± 2% at 10% cholesterol; non-statistically significant differences were observed between groups. Despite the lack of statistical significance, the observed trends suggested that increasing cholesterol content may enhance encapsulation efficiency and improve laser responsiveness. Based on these findings, a formulation containing 8% cholesterol was selected for further studies as a compromise between the 5% and 10% groups, exhibiting a lower free-drug fraction and enhanced laser-triggered release compared with lower-cholesterol formulations. Increasing cholesterol content above 20% led to the formation of non-uniform NPs and reduced solubility in PBS; therefore, further investigation was not pursued.

**Figure 3.**
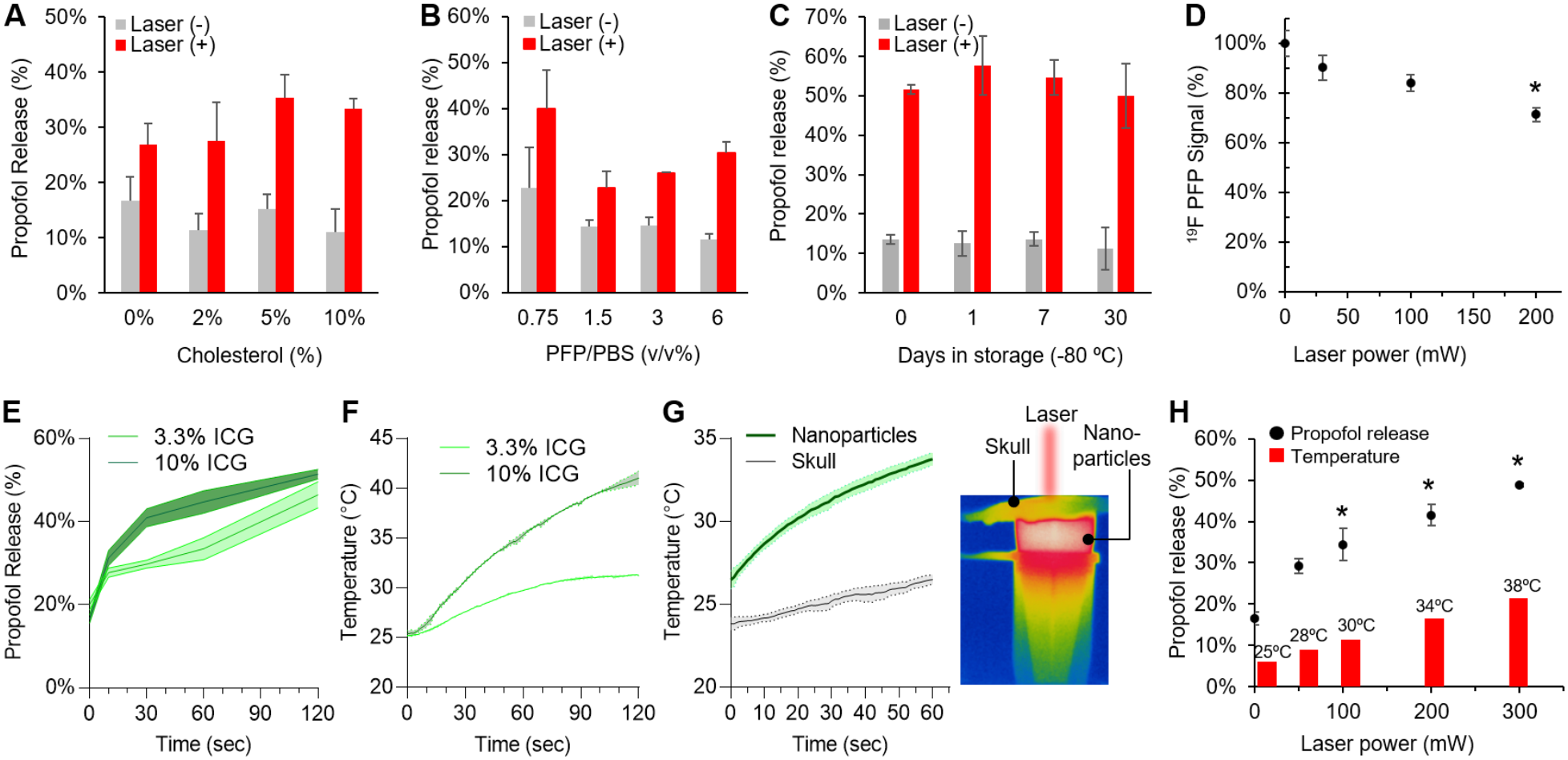
Characterization of NPs *in vitro*. Quantification of non-encapsulated propofol (free fraction) and laser-triggered release in formulations **(A)** with increasing cholesterol content (0%–10% w/w), **(B)** increasing PFP volume compared to PBS (0.75% −6%), **(C)** and days in storage (no storage versus 1, 7, and 30 days in storage). Laser applied at 200 mW for 1 min. Data are shown as mean ± SD, n = 2. **(D)** ^19^F NMR signal of the NPs normalized to the no laser signal (laser off) after exposure to various laser powers for 1 minute each. Data presented as mean ± SD, n = 2. Significance was tested between the no-laser (0 mW) condition and different laser powers (*, p<0.05). Drug release profile from NPs in **(E)** and temperature change in **(F)** over time during irradiation with a 200 mW NIR laser using two different concentrations of ICG (w/w% relative to polymer mass). data presented as mean ± SD, n = 3. **(G)** Temperature change in the *ex vivo* rat skull and in the NPs after irradiation of a 200 mW NIR laser, as shown in the picture to the right. Data presented as mean ± SD, n = 3. **(H)** Laser-triggered propofol release from NPs irradiated at increasing NIR laser powers (50–300 mW), using a pulsed cycle of 2s on / 1s off for 1 min. Measured parameters include propofol release (black) and final temperature (red). Data presented as mean ± SD, n = 3. Significance was tested between the no-laser (0 mW) condition and different laser powers (*, p<0.05).

We then evaluated the effect of increasing PFP content on free drug fraction and laser-triggered release by formulating NPs with PFP-to-PBS volume ratios of 0.75%, 1.5%, 3%, and 6% (v/v; Figure 3B). As PFP concentration increased, the free propofol fraction decreased by 48% from 23 ± 9 % at 0.75% PFP to 12 ± 1 % at 6% PFP. Laser irradiation at 200 mW for 1 min shows a trend toward increased drug release with increasing PFP content. The 6% PFP formulation demonstrated the optimal combination, with a low free drug fraction and a relatively high laser-triggered release of 30 ± 2 %, yielding the highest fold change (2.5). Based on these findings, the 6% PFP formulation was selected for further optimization and *in vivo* testing. We next evaluated the effect of increasing PFP partial volume (3–24%) on propofol loading, nanoparticle concentration (particles/mL), particle size, and zeta potential (Figure S3). Higher PFP fractions increased nanoparticle counts and, therefore, the total drug dose per mL, while particle size remained unchanged. We tested drug release with and without laser, without storage, and at −80 °C for 1, 7, and 30 days. No significant effect was observed with or without the laser across all storage durations (Figure 3C).

We next analyzed the nanoparticle solution using ^19^F NMR and successfully identified the PFP signal (Figure 3D). Based on this signal, we monitored changes in PFP content under different laser irradiation conditions to assess whether laser exposure induces PFP release—potentially via membrane rupture and subsequent drug release or via membrane expansion without PFP loss. A dose-dependent reduction in PFP signal was observed, with a 39 ± 5% decrease after irradiation at 200 mW for 1 min.

We evaluated the laser-triggered release of propofol and the time-dependent temperature change at two ICG concentrations, 3.3% and 10% (w/w% relative to polymer mass). We demonstrated greater propofol release in the 10% ICG formulation (with 3.3% ICG, the drug release was 33%, and with 10%, it was 45%) (Figure 3E), as well as greater temperature elevation (29.5 °C vs 35 °C; Figure 3F). To evaluate the effect of the skull on irradiation efficiency, we measured temperature changes using an *ex vivo* male rat skull. The skull was placed above a PCR tube containing the NPs suspension and irradiated with a 200 mW NIR laser. NIR light transmitted through the skull produced substantial photothermal heating of the NPs: over 60 s, the NPs suspension temperature increased by approximately 7°C (from 26.5°C to 33.7°C), compared with an approximately 2.5°C increase in the skull itself (from 24°C to 26.5°C), demonstrating that sufficient NIR energy was transmitted through the skull to induce pronounced photothermal heating of the NPs suspension (Figure 3G). We evaluated the laser-triggered release of propofol by applying NIR laser irradiation at varying power levels (50, 100, 200, and 300 mW), in a 2s on/1s off cycle for 1 min. For each condition, we measured the final temperature and ICG fluorescence intensity (Figure 3H). A clear, dose-dependent increase in propofol release was observed, with 49 ± 0.4% at 300 mW. This was accompanied by a corresponding rise in temperature from 25 °C to 38 °C. These findings collectively confirm that the system is laser-responsive, thermally activated, and capable of on-demand drug release.

### 2. In vivo characterization of drug release

To determine appropriate laser parameters for *in vivo* experiments, we measured laser transmittance through the mouse skull at various laser power levels using a laser power meter (Figure 4A). We simultaneously monitored temperature changes on the skull surface after 3 min of pulsed-mode laser exposure with a 2s on/1s off cycle (Figure 4B). Based on these measurements, we selected a 600 mW laser power setting, which increased the skull surface temperature from 24°C to 27.1°C and resulted in approximately 280 mW of laser transmitted through the skull. The *in vitro* propofol release data (Figure 3H) indicated that a 300 mW laser for 1 min released approximately 50% of the drug.

**Figure 4.**
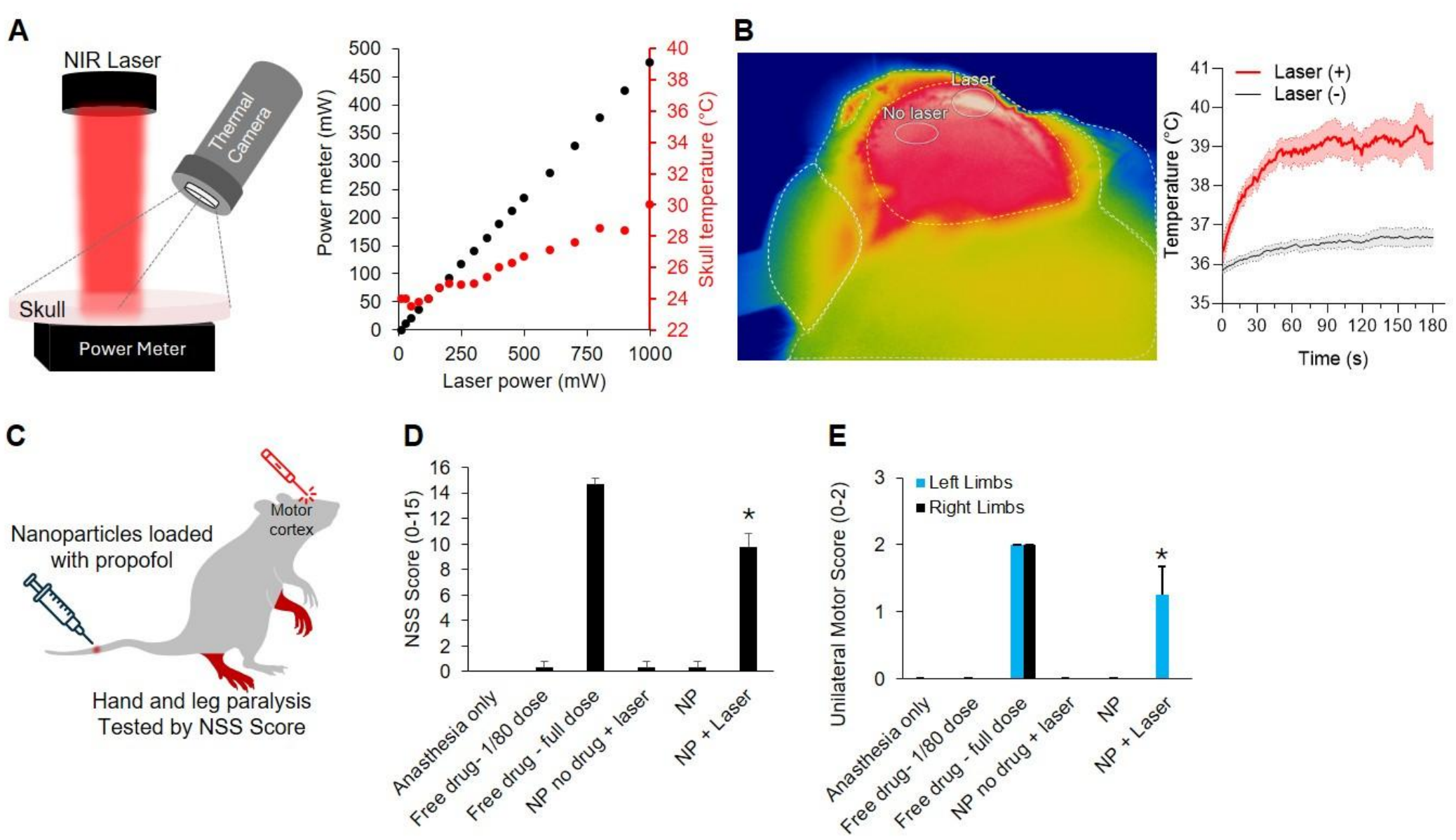
*In vivo* demonstration of NIR laser-triggered drug release from NPs targeted to the mouse motor cortex. **(A)** The left panel shows the experimental setup used to measure the transmittance of an 808 nm NIR laser through an *ex vivo* rat skull. A laser power meter was placed beneath the skull. The right panel shows the data acquired for light transmittance (black data points, left y-axis). Simultaneously, surface temperature on the skull was recorded after 3 min of laser irradiation using a 2s on/1s off cycle (red data points, right y-axis). **(B)** The left panel shows a representative thermal image of a shaved mouse skull showing the irradiated site over the right motor cortex (laser; white circle) and the contralateral, nonirradiated site (No laser; white circle). The right panel shows the time course of temperature changes at the laser focus and contralateral site during the 3 min of laser exposure. **(C)** Illustration of NPs injection to mice with subsequent NIR irradiation and NSS testing. **(D)** NSS measured several min after intervention in each experimental group: Anesthesia only = no injection (n=3), free propofol injection at high dose (n=3), free propofol injection at low dose (n=3), injection of NPs without propofol + laser (n=3), injection of NPs without laser (n=3), and injection of NPs + laser (n=4). Laser irradiation was applied at 808 nm, 600 mW, with a 2s on/1s off cycle for 3 min. **(E)** NSS scores are decomposed to the motor components only, separately analyzed for right limbs (hand and leg; black) and the left limb (blue). Data presented as mean ± SD. Significance was tested between NPs no prop + laser and NPs + laser using a two-tailed unpaired t-test (*, p<0.05).

To demonstrate spatially localized drug release from NPs *in vivo*, we targeted the primary motor cortex (M1) of the mouse brain and assessed motor function impairment in the contralateral limb as a readout of local drug activity (Figure 4C). The mice underwent a standardized neurological severity score (NSS) test at baseline, 3 minutes after the intervention, and 30 minutes after the intervention. During the laser intervention, we recorded local temperature changes and ICG fluorescence. At the laser focus, we observed an increase in scalp temperature from 33–34°C to 38°C using 600 mW of laser power delivered in a 2s on/1s off pulsed mode for 3 min. In contrast, the contralateral hemisphere showed only a mild increase from 34°C to 34.5°C, confirming the spatial specificity of the laser-induced heating.

Neurological function was assessed using the NSS test to determine whether laser-triggered propofol release resulted in measurable functional effects. NSS evaluations were performed before the intervention, immediately after treatment, and 30 minutes later to assess both onset and duration of any deficits. Baseline NSS scores were zero across all groups (Table S1). Post-intervention analysis revealed a significant increase in NSS score exclusively in the NPs + laser group (Figure 4D), which is mainly evident in the unilateral motor score section of the NSS (Figure 4E), indicating a localized motor deficit likely due to propofol release at the targeted cortical site. No significant changes in NSS were observed in the NPs group without laser, suggesting that drug release was laser-dependent. Similarly, the group receiving NPs without propofol + laser showed no significant effect, supporting the conclusion that neither laser exposure nor NPs heating alone accounted for the observed motor impairment. Another NSS score was obtained 30 minutes after the intervention to assess the duration of effect. In all groups, the NSS score returned to baseline at 0 (Table S1), indicating that the observed effect was transient. This supports the hypothesis that the motor impairment was explicitly due to localized drug release, rather than nonspecific or permanent effects such as tissue damage or thermal injury.

To evaluate propofol release in the brain, propofol levels were quantified in mouse brain sections using desorption electrospray ionization–mass spectrometry (DESI-MSI).[22, 23] Laser irradiation was stereotactically delivered to the right hemisphere at lambda +5.1, with the contralateral hemisphere serving as an internal control (Figure 5A). Brains were harvested immediately after treatment, cryosectioned (10 µm), and analyzed under identical DESI-MSI conditions. Propofol levels are presented in arbitrary units (a.u.) and reflect relative abundance within each section (Figure 5B). The following groups were analyzed: PBS, free high-dose propofol, NPs without propofol + laser, propofol-loaded NPs without laser (NP(+)/Laser(−)), and propofol-loaded NPs with laser activation (NP(+)/Laser(+)).

**Figure 5.**
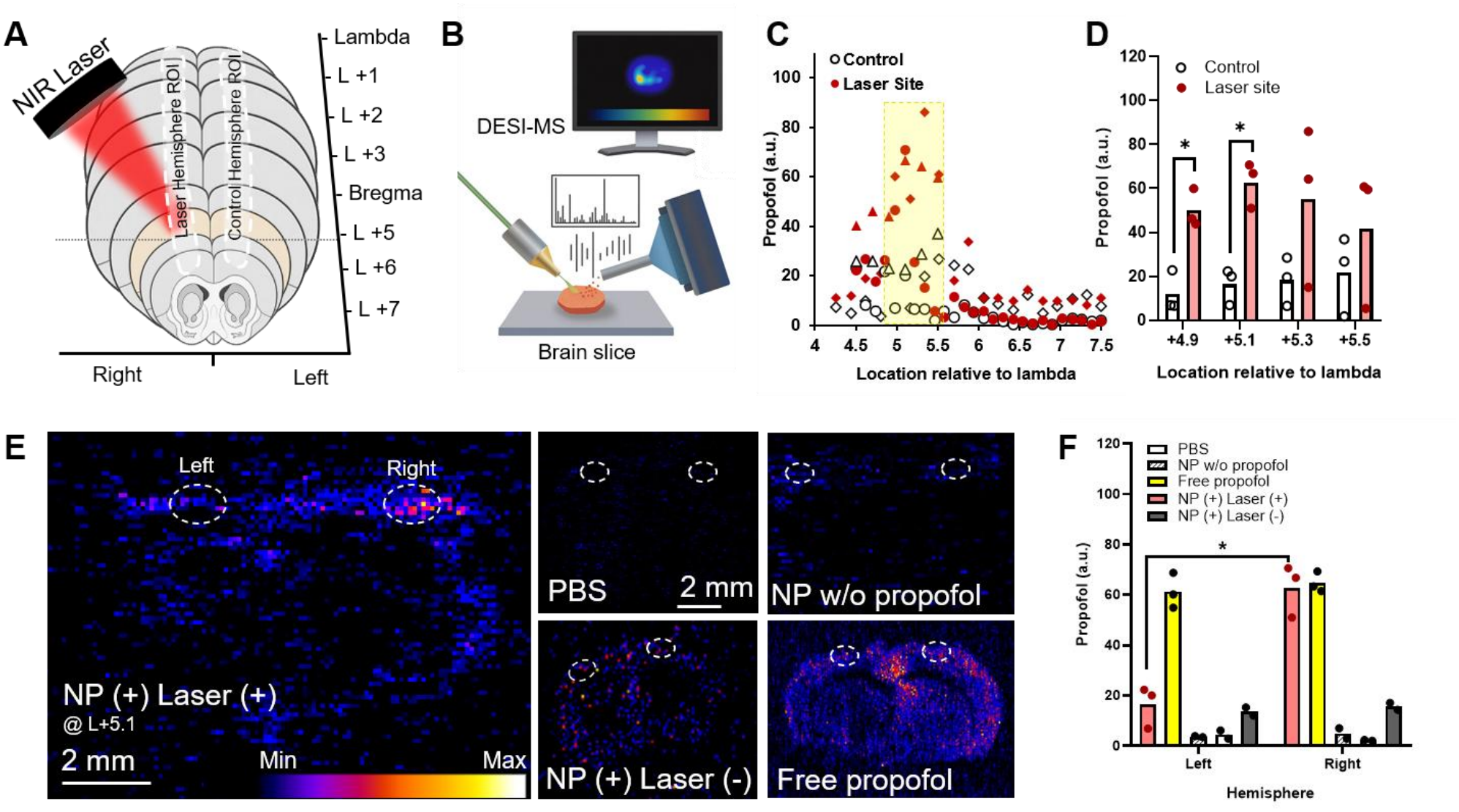
Spatially localized *in vivo* brain propofol after laser-triggered release from NPs. **(A)** Schematic of a coronal mouse brain section; the dashed line marks the laser site at lambda 5.1 in the right hemisphere. **(B)** Workflow for DESI-MSI on 10 µm-thick sections acquired right after intervention for each group. **(C)** Propofol measurements of the NPs + Laser group (n=3) for the laser-irradiated (red) and control (white) hemispheres. Each shape represents a different mouse brain section (circle, triangle, and diamond). Propofol measurements are in arbitrary units (a.u.) and reflect relative abundance within the sections. **(D)** Focused comparison within lambda 5.5–4.9, showing means ± SD for right vs left (n = 3), * p-values < 0.05, two-tailed t-test. **(E)** Representative DESI-MSI images (propofol intensity heat maps) at lambda 5.1 for: PBS (n=2), NPs without propofol (n=2), NPs(+) laser (−) (NPs without laser, n=2), Free propofol (n=3), and NPs (+) laser(+) (NPs with laser, n=3). Dashed circles denote left/right ROIs. **(F)** ROI-based quantification of propofol (a.u.) by hemisphere for the same groups as in E (mean ± SD), * p-values < 0.005, two-tailed t-test.

At the laser coordinate (+5.1), the NP(+)/Laser(+) group showed a marked increase in propofol signal in the irradiated right hemisphere (63.8 ± 8.5 a.u.) compared to the left hemisphere (16.4 ± 6.8 a.u.), corresponding to a 3.8-fold difference (p = 0.004) (Figure 5C). This hemispheric difference was not observed in PBS, NPs without drug, or NP(+)/Laser(−), indicating that both drug loading and laser activation are required for local release (Figure 5D).

DESI-MSI images, together with ROI analysis of the irradiated cortical region (Figure 5E), were performed on matched areas in both hemispheres at lambda +5.1 and demonstrated a focal propofol signal confined to the irradiated cortex in NP(+)/Laser(+), whereas free propofol produced a bilateral distribution across both hemispheres. The signal intensity at the laser site in NP(+)/Laser(+) was comparable to that observed after systemic injection of free propofol but remained spatially restricted. Free propofol produced high bilateral levels without lateralization (Right: 61.5 ± 5.9 a.u.; Left: 64.5 ± 3.1 a.u.). NP(+)/Laser(−) showed lower and symmetric levels (Right: 15.7 ± 1.4 a.u.; Left: 13.7 ± 1.6 a.u.), indicating limited passive release. Minimal background signal was detected in NPs without propofol + laser (Right: 2.9 ± 2 a.u.; Left: 3.9 ± 0.2 a.u.) and in PBS controls (Right: 2.2 ± 0.15 a.u.; Left: 4.55 ± 1.6 a.u.) (Figure 5F). Together, these results demonstrate localized, laser-triggered propofol release *in vivo*, achieving high cortical levels at the target site while limiting exposure in the contralateral hemisphere.

### 3. Biodistribution and kinetics of the nanoparticles

To evaluate the biodistribution of the NPs, major organs were harvested from mice at 1 and 30 minutes after intravenous injection and imaged for NIR fluorescence from ICG encapsulated in the NPs (Figure 6A). A strong fluorescence was observed in the liver as early as 1-minute post-injection, with further accumulation at 30 minutes, indicating hepatic uptake and retention. At 1-minute, moderate fluorescence was also detected in the lungs, kidneys, heart, and spleen, suggesting initial systemic distribution. By 30 minutes, fluorescence intensity decreased in most organs except the liver, indicating rapid clearance from circulation and preferential hepatic accumulation. Notably, the brain exhibited negligible fluorescence at all time points, consistent with the limited penetration of nanoparticles across the BBB. Quantification of fluorescence intensity confirmed these trends, with the liver showing the highest signal at 30 minutes and minimal accumulation in the brain across all conditions (Figure 6B). Fluorescence tracking of ICG encapsulated within the NPs served as a proxy for blood circulation kinetics. A maximal fluorescence signal was observed approximately 15 sec post-injection, followed by a gradual decline to ∼50% of the peak value within 2.5 min (Figure 6C).

**Figure 6.**
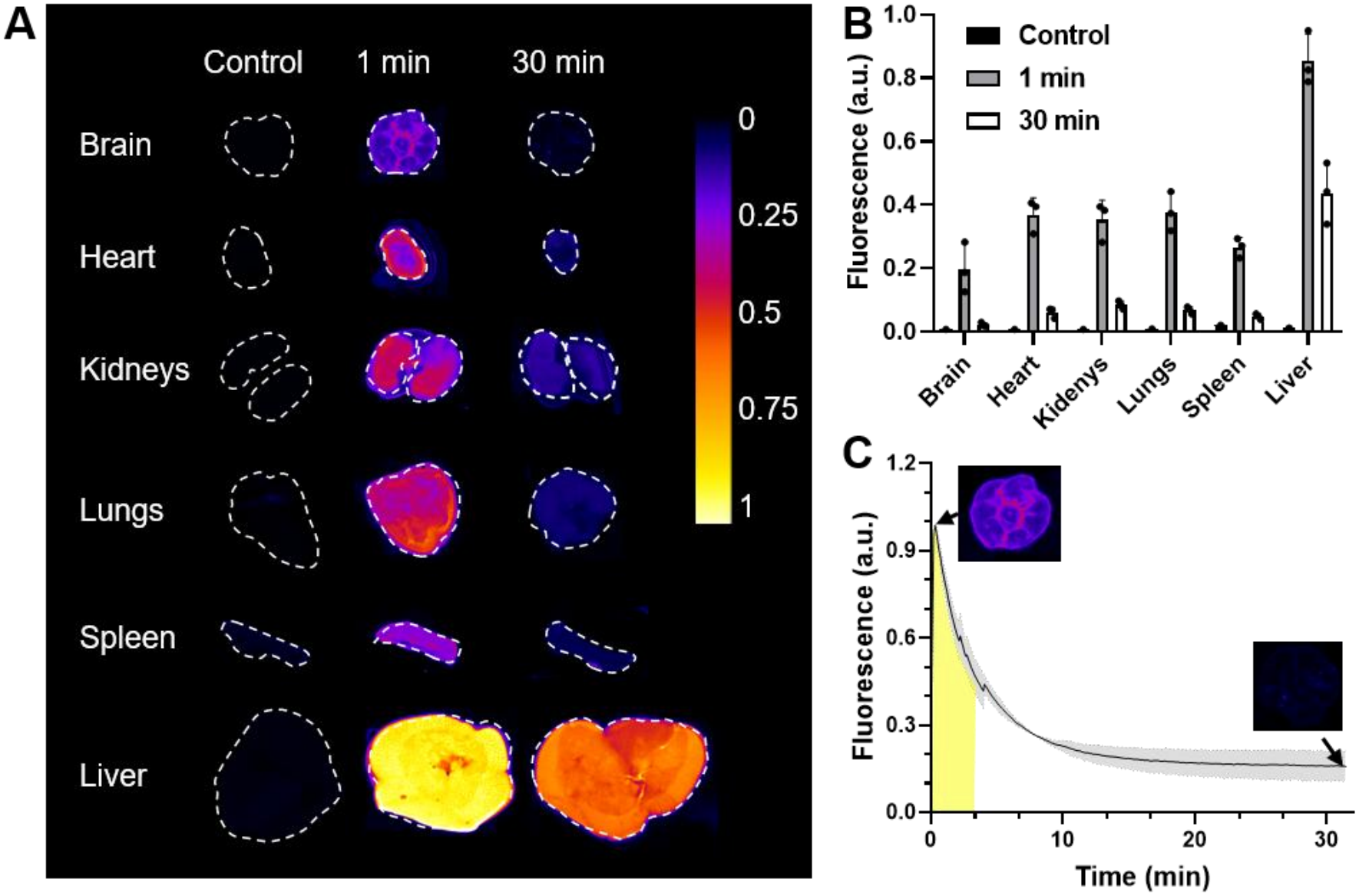
Biodistribution and kinetics of nanoparticles in mouse tissue. **(A)** Representative fluorescence intensity in the NIR range that is attributed to the ICG signal in the NPs following injection of NPs in the brain, heart, kidneys, lungs, spleen, and liver. The control group received no nanoparticle injection, and two additional groups received nanoparticle injection; the mice were sacrificed at 1 min and 30 min. **(B)** Normalized fluorescence signal for each organ and study group (control n=1, 1 min post-injection n=3, and 30 min post-injection n=3). **(C)** Normalized fluorescence signal in the brain with higher temporal resolution that was acquired *in vivo* using NIR probe (IRINA, Photon etc.), for up to 30 min, n=3.

## Discussion

This study introduces laser-triggered, localized drug release in the brain using a biocompatible nanoparticle platform that enables intravascular delivery to a specific site, thereby avoiding the need for NPs to cross the BBB. We demonstrate optimization of the system’s biophysical properties to maximize both effect and safety and characterize its *in vivo* biodistribution. *In vivo*, focal NIR activation of the circulating nanoparticles produced a localized neurological effect while requiring a substantially lower total propofol dose than systemic free-drug administration. Specifically, whereas systemic propofol induces global sedation,[24] the NPs platform produced transient motor impairment only in the region exposed to the NIR laser. This indicates that our delivery system can limit drug action to a specific location, potentially reducing systemic side effects.

The composition of our NPs was validated through elemental analysis. EDS analysis confirmed successful encapsulation of the key components, detecting a fluorine signal (attributed to the PFP core), a sulfur signal (from ICG), and carbon and oxygen signals from the PEG-PLGA polymer matrix. The detection of fluorine confirms the retention of the volatile PFP component. Based on the immiscibility of PFP with both the aqueous phase and the polymer matrix,[25] we infer a structured arrangement where the inert PFP segregates into a distinct core. To elucidate the release mechanism, we quantified PFP content by ^19^F NMR. We observed a laser-induced reduction in the fluorine signal, indicating loss of PFP from the NPs, with a 39 ± 5% decrease in the PFP signal after 1 min of 200 mW laser irradiation. Given the high volatility and low water solubility of PFP (∼0.46 mg/L) [14], we assume that NIR irradiation led to the release of PFP from the NPs. These results align with previous reports demonstrating that NIR irradiation of ICG can generate substantial localized heating within NPs, reaching temperatures up to 50 °C, as measured with fluorescent thermometers.[26] Together, these findings support a photothermal mechanism in which ICG-mediated heating induces PFP vaporization, providing the physical basis for triggered nanoparticle destabilization and drug release. In addition, the presence of fluorine in PFP could, in the future, enable ^19^F MRI to track the NPs *in vivo* circulation, offering a potential strategy for dual functionality as both a diagnostic agent and a drug-release vehicle. Another noteworthy feature of our formulation is the strongly negative zeta potential (−38 mV). A high-magnitude zeta potential induces electrostatic repulsion between particles, helping prevent aggregation.[27]

We optimized the NPs formulation to maximize laser-triggered release while maintaining stability. Cholesterol was incorporated into the polymer matrix as a membrane-stabilizing molecule, based on prior evidence that it can improve the integrity of lipid–polymer hybrid NPs. [21] In our results, adding cholesterol (up to 8% of polymer mass) modestly reduced the “free” (unencapsulated) drug fraction. While the trends did not reach statistical significance, they align with reports in the literature indicating that cholesterol can enhance drug retention and impart a more controlled release profile for PLGA-based carriers, as it likely fills gaps in the polymer matrix or reinforces the nanoparticle shell, thereby reducing leakage of the hydrophobic drug (propofol). We selected an intermediate cholesterol content of 8% as an optimal balance that avoided nanoparticle aggregation while providing good laser responsiveness. We also varied the PFP core loading and the ICG content in the formulation. Increasing the PFP volume fraction (up to 6% v/v in the emulsion) tended to decrease the free drug fraction and, to some extent, improve the laser-triggered release. Likewise, 10% ICG produced greater photothermal heating and, consequently, more drug release than 3.3% ICG. The ICG concentration also influenced the absolute temperature achieved under laser irradiation, with the higher dose raising the local temperature more steeply. Ultimately, the formulation we carried forward into *in vivo* testing (8% cholesterol, and 10% ICG, w/w% relative to polymer mass and ∼6% PFP v/v% relative to solution volume) was chosen to maximize triggered release – *in vitro*, this formulation released nearly 50% of its propofol payload within 1 minute of laser exposure at 300 mW. Such on-off controllability is a key feature of our system, indicating that the drug remains largely sequestered until thermal activation.

A critical consideration for translating this technology into neurological applications is the ability of NIR light to penetrate the skull and deliver sufficient energy to activate the nanoparticles. We performed ex vivo transmittance measurements through rodent skulls and found that approximately 50% of the incident 808 nm laser power was transmitted under our experimental conditions, consistent with previous reports of ∼50–70% transmittance at this wavelength in rodent skulls.[28] Thermal imaging during the 3-minute pulsed irradiation showed a localized temperature increase of approximately 4 °C at the irradiated site, from ∼34 °C to ∼38 °C, while the contralateral hemisphere exhibited only minimal heating. A 600 mW incident power was therefore selected for the in vivo experiments, corresponding to approximately 280 mW transmitted through the skull. At this transmitted power, circulating nanoparticles were successfully activated through the intact skull, resulting in localized drug release and a measurable neurological response.

The use of 808 nm provides an effective balance between transcranial tissue penetration and ICG’s strong absorption, enabling efficient photothermal activation of the NPs. Importantly, the present results demonstrate that sufficient optical energy can be delivered noninvasively through the intact skull to trigger the system *in vivo*. Translation to larger brains will require optimization of irradiation geometry, wavelength, and dosimetry to maintain adequate energy at the target site, but the underlying release mechanism remains unchanged. Thus, the current findings provide a quantitative basis for further scaling of transcranial NIR-triggered intravascular drug release.

The preliminary *in vivo* efficacy of our system was demonstrated using an NSS assay, essentially a battery of motor function tests. Only the group of mice that received propofol-loaded NPs and laser irradiation exhibited significant neurological deficits (mean NSS ∼3 several minutes post-intervention, versus ∼0 in all control groups except for the positive control group of free high-dose propofol). Crucially, the deficits were lateralized: specifically, mice showed clear impairments in the forelimb and hindlimb on the side contralateral to the laser-targeted motor cortex, whereas the ipsilateral limbs were largely unaffected. This mirrors the expected outcome of a focal pharmacological inactivation of the right motor cortex (i.e., causing left-sided motor impairment). No such effect was observed in mice that received NPs without laser or laser without propofol, confirming that the combination of NPs + laser (i.e., localized drug release) was required to produce the change. These findings support the conclusion that our platform can achieve site-specific drug action in the brain.

The neurological effect was transient and reversible. NSS values returned to baseline within 30 min after NIR activation, demonstrating recovery of motor function within the experimental observation period. This temporal profile is consistent with the rapid redistribution and short duration of action of propofol, which has an initial distribution half-life of approximately 2–4 min. Importantly, the rapid onset and subsequent recovery demonstrate temporal control over the pharmacological response: focal NIR activation produces a localized neurological effect that resolves as the released propofol is redistributed and metabolized. Together with the spatially restricted motor impairment, these findings demonstrate that the platform provides both spatial and temporal control over drug action *in vivo*.

To directly determine the spatial distribution of propofol following NIR activation, we performed DESI-MSI on brain tissue sections. In mice treated with propofol-loaded NPs and NIR irradiation, the propofol signal in the irradiated motor cortex was 3.8-fold higher than in the contralateral hemisphere, whereas no comparable lateralization was observed in the control groups. Notably, the propofol signal at the irradiated site was comparable to that measured following high-dose systemic free-propofol administration, while remaining spatially restricted to the targeted hemisphere. In contrast, free propofol showed a bilateral distribution in the brain. Together, these data establish a direct correspondence between focal NIR activation, localized propofol accumulation, and the lateralized neurological effect observed *in vivo*.

Biodistribution analysis further supported the platform’s intended intravascular mode of action. Shortly after intravenous administration, nanoparticle-associated fluorescence was detected across peripheral organs. By 30 min, the dominant signal was observed in the liver, with lower levels in the spleen and minimal signal in the other organs examined, consistent with clearance via the mononuclear phagocyte system.[20] Importantly, the brain consistently showed negligible nanoparticle-associated fluorescence, as assessed by ICG fluorescence in the extracted tissue. This distribution is consistent with the limited ability of large nanoparticles (∼390 nm) to cross an intact BBB and indicates that substantial accumulation of NPs within the brain is not required to generate the localized pharmacological effect observed after NIR activation. Instead, the nanoparticles are designed to function primarily as circulating intravascular drug reservoirs, while the released small-molecule propofol can reach the adjacent neural tissue. This separation between nanocarrier biodistribution and the site of drug action is a central feature of the platform and may mitigate concerns about persistent accumulation of nanoparticles in the brain parenchyma.

While accumulation in the liver might raise concerns about hepatic side effects or limits on dosing frequency, it is worth emphasizing that all components of the NPs are biocompatible and biodegradable. PLGA is metabolized over time into non-toxic byproducts (lactic and glycolic acids)[15], and PEG is metabolically inert and cleared intact.[16] ICG is an FDA-approved imaging agent routinely used in patients (uptake by the liver and excreted in bile),[29] and PFP is an inert fluorocarbon that should be expelled via the lungs if it escapes encapsulation.[17–19]

The modular nature of our NPs platform means it could be adapted to carry different therapeutic payloads beyond propofol. We chose propofol as a model drug for its well-characterized effects and short action, but one could envision encapsulating antiseizure drugs, neuroprotective agents, thrombolytics, or immunomodulators. That said, several challenges remain, including managing the depth of NIR light penetration into tissue and tailoring the formulation to accommodate a broader range of drugs and enable prolonged blood circulation. On the technical side, real-time monitoring of drug release and effect is another area for future work.

In summary, this work provides a foundational demonstration that systemically administered NPs can be triggered to release drugs on demand in specific brain regions, yielding a more targeted therapeutic effect with minimal systemic involvement and toxicity.

### Conclusions

We developed a NIR-responsive nanoparticle platform that enables localized brain drug delivery through noninvasive transcranial activation of systemically circulating nanocarriers. The integration of photothermal and phase-change components provided power-dependent propofol release, while focal irradiation of the motor cortex produced rapid, reversible, and lateralized neurological effects in mice. DESI-MSI confirmed preferential propofol localization within the irradiated cortical region, and biodistribution analysis demonstrated negligible nanoparticle retention in the brain. Together, these findings support a drug-delivery strategy in which circulating nanoparticles can serve as remotely activated reservoirs, enabling spatially selective pharmacological activity without requiring substantial accumulation of the nanocarrier in the target tissue. This approach expands the possibilities for externally controlled nanomedicine and provides a foundation for developing light-responsive platforms for localized neurological interventions.

## Experimental section

### 1. Chemicals

Cholesterol and Polyethylene glycol methyl ether-block-polylactide-co-glycolide (PEG-PLGA; PEG Mn 2,000, PLGA Mn 4,500) was purchased from Sigma-Aldrich, (Rehovot, Israel). Perfluoro-n-pentane (PFP) was purchased from Strem Chemicals Inc. (Newburyport, MA, USA). Indocyanine Green (ICG) was purchased from AA BLOCKS, INC (San Diego, United States). Propofol was purchased from ChemScene (Monmouth Junction, NJ, USA). Tetrahydrofuran (THF) and n-Hexane were purchased from Merck Millipore (Billerica, MA, USA). Glycerol was purchased from Alfa Aesar (Ward Hill, MA, USA).

### 2. Nanoparticles Fabrication

The following materials were dissolved in THF at a mass ratio of 25:2:5:2.5 (PEG-PLGA: cholesterol: propofol: ICG). An equal volume of phosphate-buffered saline (PBS) was then added, ensuring a 1:1 v/v THF-to-PBS ratio. The solution was mixed thoroughly, left overnight in a chemical hood, and then rotary-evaporated under a 20 mbar vacuum to remove any remaining THF. To the resulting solution, 6% v/v PFP was added, and the mixture was sonicated in a bath sonicator for 5 min at 4°C. The solution was centrifuged three times, with PBS washes after each cycle to remove any residual material. Next, the solution was diluted by a factor of 3.5 and then extruded 1 time through a 0.8 μm-pore-size polycarbonate membrane at an N_2_ pressure of 40-50 PSI using a Lipex extruder (Evonik, Canada) at room temperature. Then, 0.7% w/v glycerol was added to the final solution, and aliquots were prepared. The aliquots were briefly immersed in liquid nitrogen for a few seconds, then stored at −80°C for future use.

### 3. Measurement of drug release in vitro

Propofol is a highly lipophilic compound, with a logP of 3.79 [30]. This property allowed us to extract free propofol using the organic solvent hexane, which does not dissolve in the NPs’ water-based emulsion. To measure the propofol content in the NPs, the free fraction and the amount of drug released by various triggers, three types of groups were compared (further information is presented in Figure S1):

A. Plain: This group represents the total amount of drug that is encapsulated in the NPs, as well as the drug that was not encapsulated. The nanoparticle solution was collected, dissolved in 100% ethanol at a 1:3 (v/v) ratio, and thoroughly mixed in a 0.2 ml tube.
B. Hexane: This group represents the free fraction of the drug that was not encapsulated in the NPs. Hexane was added to the nanoparticle solution at a 1:2 (v/v) ratio for 1 min. Then, the nanoparticle solution was collected, dissolved in 100% ethanol at a 1:3 (v/v) ratio, and thoroughly mixed in a 0.2 ml tube.
C. Trigger release: This group represents the amount of drug that was released from the NPs in response to various triggers – heating, laser irradiation, or time at room temperature. In this group, the trigger was applied, followed by adding Hexane to the nanoparticle solution at a 1:2 (v/v) ratio for 1 min. Then, the nanoparticle solution was collected, dissolved in 100% ethanol at a 1:3 (v/v) ratio, and thoroughly mixed in a 0.2 ml tube.

Heating was performed in a thermocycler at the specified temperature for the specified time; laser irradiation was performed using the IRINA device (“Photon etc.”, Canada) at 808 nm with various intensities and exposure durations.

### 4. Animals

ICR mice (n = 70, 39 g ± 5 g) were obtained from the Hebrew University Authority of Biological and Biomedical Models under ethical approval number 24-17507-3. Animals were housed in the animal facilities 3–6 days after delivery for acclimatization and fed ad libitum. On the experimental day, animals were transferred to the lab and anesthetized within one hour of arrival. Experimental workflow in vivo is described in Figure S2.

### 5. Localized propofol release in vivo

Prior to each experiment, a neurological severity score (NSS, elaborated in the next section) test was conducted to determine baseline scores in the mice. They were then anesthetized in a chamber with 3.3% isoflurane at a flow rate of 440 ml/min for 5 min. Afterward, anesthesia was maintained nasally at a flow rate of 50 ml/min with 3.3% isoflurane. Eye ointment was applied, and the head was shaved with clippers; any residual hair was removed with depilatory cream. We stabilized the mice’s heads using ear bars. For NIR laser-irradiation experiments, the lambda point was identified and marked. The primary motor cortex (M1) was located at +5 mm anterior and +1 mm lateral to lambda and was marked accordingly. The 808 nm NIR laser was centered on M1 with a 5 mm-diameter beam. Mice then received a 250 µL intravenous injection of NPs via the tail vein, followed by laser irradiation initiated 1 min later, lasting 3 min in a 2-s on, 1-s off cycle at 600 mW. A thermal camera recorded head heating throughout the procedure. Regardless of laser use, mice remained under anesthesia for a total duration of 40 min. After anesthesia, the mice were allowed to recover for 3 min, after which the second NSS test was initiated to assess the effect of each intervention on neurological function. Afterward, the mice were given 30 min to rest, and a third NSS test was performed to assess recovery of functional activity following the intervention. Then the animal was sacrificed by induction of anesthesia and subsequent decapitation. The entire procedure lasted approximately 80 minutes per mouse (Figure S2A). These are the groups that were tested, named after the intervention that was done during the anesthesia period:

1. No Injection (n=3): Mice underwent the whole procedure without injection or laser exposure. This group accounted for the effect of anesthesia on the NSS test.
2. Free Propofol, High Dose (n=3): Mice received a therapeutic propofol dose (30 mg/kg). For mice weighing 39 g, this corresponded to 1.2 mg of 120 µL of 10 mg/mL propofol solution. These mice were not exposed to NIR laser irradiation. This group assessed propofol’s direct effects on the NSS test as a positive control.
3. Free Propofol, Low Dose (n=3): Mice were injected with a 250 µL dose of free propofol equivalent to that encapsulated in NPs (62 µg/mL). No NIR laser was applied. This group compared the effects of free versus nanoparticle-encapsulated propofol.
4. NPs Only (n=3): Mice received 250 µL of NPs without laser exposure. This group tested whether NP alone influenced the NSS test.
5. No Propofol NPs + Laser (n=3): Mice were injected with 250 µL of NP that did not contain propofol at all and then subjected to NIR laser irradiation of M1 as specified above. This group examined whether NPs components, excluding the drug, combined with laser exposure, impacted the NSS test.
6. NP + Laser (n=4): Mice were injected with 250 µL of NP and exposed to NIR laser irradiation of M1 as specified above. This group measured the effect on the NSS test following NIR laser-triggered drug release from NPs.

For desorption electrospray ionization mass spectrometry imaging (DESI-MSI) analysis,[23] a separate cohort of mice underwent the same anesthesia and intervention protocol described above (Fig. S2B), without behavioral testing. Mice were anesthetized with isoflurane and maintained under anesthesia for a total of 40 minutes. During this period, the designated intervention (intravenous injection ± laser irradiation) was performed with the same injection volume and laser irradiation. Immediately at the end of the 40-minute anesthesia period, mice were sacrificed by decapitation. Brains were rapidly extracted and immersed in cold isopentane pre-cooled on dry ice for 5 seconds. The brain tissue was then cryosectioned into 10-µm-thick coronal slices. The following groups were included in the DESI-MSI study, with the same descriptions as shown in the functional tests: PBS (n=2), free propofol at high dose (n=3), NPs without propofol + laser (n=2), NPs only (n=2), and NPs + laser (n=3).

### 6. Measurement of Neurological Severity Score (NSS)

Measurement of NSS was based on a previously published method [31], which was modified for mice and included the following sections: exit from a circle, hemiplegia, straight walk, startle response, seeking, placing reflex, beam balancing, beam walk, and pedal pain reflex. The maximum score for this test is 15, indicating the highest level of disability, while the minimum score is 0, indicating no disability. Additional information on the NSS score is available in Table S1 of the supplementary materials.

### 7. Physical Characterization

The NPs’ mean size, size distribution, and surface charge were measured using dynamic light scattering (DLS) by the Zetasizer Nano ZSP (Malvern Instruments) at 25 °C. DLS measurements were performed in a Poly (methyl methacrylate) (PMMA) cuvette using 30 µL of NPs in 970 µL of PBS. Zeta potential was measured using a zeta cell cuvette DTS 1070 (Dr. Golik) with 10 µL of NPs in 990 µL of DDW. NPs size and number per mL was determined by NanoSight NS300 instrument (Malvern Panalytical, UK) coupled with nanoparticle tracking analysis (NTA). Samples were measured at several serial dilutions to ensure optimal particle concentration. Data acquisition and analysis were performed using the instrument’s integrated NanoSight NTA software, which automatically tracks and processes the Brownian motion of individual particles to calculate size distribution and particle number concentration.

### 8. Electron microscopy

For grid preparation (activation of the surface), carbon-coated copper grids (300 mesh; Ted Pella, Inc.) were placed in a plasma cleaner (Harrick Plasma PDC-32G), with the vacuum pump run for 5 minutes, followed by 30 seconds of plasma exposure to enhance surface adhesion. After activation, 2 µL of the nanoparticle suspension was deposited on each grid and left for 2 minutes to allow the particles to adsorb. Residual liquid was gently removed using filter paper. For additional drying, the grids were then transferred to a vacuum chamber (Quorum 150V S Plus) and kept under vacuum until the pressure reached 5×10^-5^ mbar. The dried samples were subsequently imaged using a scanning electron microscope equipped with a scanning transmission detector (STEM) (Apreo 2, Thermo Fisher Scientific, Ultra-High-Resolution mode).

### 9. Drug release in brain slices with DESI-MSI

DESI-MSI was performed using a DESI-MSI-coupled triple quadrupole Xevo TQ Absolute (Waters, Milford, MA, USA) with optimized parameters.[22] Propofol (molar mass = 178 g/mol) exhibits very poor ionization efficiency and weak fragmentation, making it difficult to detect by mass spectrometry. One technique to improve ionization is targeted adduct formation in negative ionization mode, with detection and monitoring of the adduct transition to the deprotonated propofol (m/z=177) by MS/MS or MRM.[32] In this study, we observed a similar pattern. The propofol adducts (unknown, *m/z*=367) consistently appeared in a high-purity propofol standard (98%) dissolved in anhydrous ethanol (600 µM propofol) and yielded a transition to deprotonated propofol (*m/z*= 177) in MRM analysis. The analysis was performed in negative-ion mode with a spray solvent composition of methanol/deionized water (98:2, v/v), delivered at a flow rate of 2 µL/min and a spray voltage of 0.7 kV. The adduct appeared in pure propofol standards and in propofol-loaded nanoparticles, but not in empty (propofol-free) nanoparticle controls (Figure S4). Based on this specificity and on the confirmed breakdown to the known deprotonated propofol *m/z* of 177, we used this adduct to identify and quantify propofol throughout our DESI-MSI analyses. Mass spectrometry conditions were set for the propofol adduct (parent m/z 367, daughter m/z 177), with a cone voltage of 20V and collision energy of 20 eV. The heated transfer line was maintained at 35°C, and imaging was conducted with a 50 µm step size. Region-of-interest (ROI) analyses were subsequently performed on the MSI ion images using high-definition imaging (HDI) software version 6.2. Average mass spectra were generated by integrating over the entire tissue area, enabling comparison.

### 10. Ex vivo fluorescence imaging for nanoparticle biodistribution

Nanoparticle biodistribution was assessed *ex vivo* using an Amersham Typhoon laser scanner (Cytiva). NPs were administered by IV injection, and mice were sacrificed 1 and 30 min after the injection (n=3 each). Organs were rapidly excised, placed in a Petri dish, and imaged directly on the scanner bed. ICG Fluorescence signal from the nanoparticle was acquired in the Cy7 channel (excitation 750 nm, emission 780 nm). Images were analyzed to determine the average fluorescence signal across the entire organ using ImageJ.

### 11. Thermal characterization using a thermal camera

Thermal measurements were performed using an infrared thermal camera system (Optris Compact Xi 400 microscope). The camera was positioned ∼10 cm from the NP solution when used in vitro, or 10 cm from the mouse when used *in vivo*, and the mouse was placed in a stereotactic frame. Temperature changes were recorded in real time and continuously stored for subsequent analysis (Optris PIX connect, v 3.24). The regions of interest (ROI) were manually defined. For each ROI, temperature values were extracted over time.

### 12. Statistical analysis

Data are presented as mean ± SD unless otherwise indicated. Statistical analyses were performed using Microsoft Excel. Pairwise comparisons were evaluated using two-tailed Student’s *t*-tests, as specified in the corresponding figure legends. Sample sizes for each experiment are reported in the Methods and figure legends. Statistical significance was defined as *p* < 0.05.

## Data availability

The data supporting the findings of this study are available from the corresponding author upon reasonable request.

## Author Information Corresponding Author

Zvi Yaari – *Laboratory for Sensing Nanomaterials and Controlled Release Technologies*, Institute for Drug Research, School of Pharmacy, Faculty of Medicine, The Hebrew University of Jerusalem, Jerusalem 9112102, Israel;

## Author

David Shaul – *Laboratory for Sensing Nanomaterials and Controlled Release Technologies*, Institute for Drug Research, School of Pharmacy, Faculty of Medicine, The Hebrew University of Jerusalem, Jerusalem 9112102, Israel, and the Department of Neurology, Hadassah Medical Organization, Jerusalem 9112102, Israel.

## CRediT authorship contribution statement

**David Shaul:** Conceptualization, Investigation, Formal analysis, Writing-original draft, Writing-review & editing. **Amani Zoabi:** Investigation, Formal analysis, Writing-review & editing. **Daniel Chachashvili:** Investigation, Formal analysis, Writing-review & editing. **Moriya Blau:** Investigation, Writing-original draft, Writing-review & editing. **Or Appelbaum:** Investigation, Formal analysis, Writing-review & editing. **Gracia Safdie:** Project administration, Resources, Writing-review & editing. **Katy Margulis:** Formal analysis, Writing-original draft, Writing-review & editing. **Dana Ekstein:** Conceptualization, Writing-review & editing. **Zvi Yaari:** Conceptualization, Investigation, Mentoring, Project administration, Resources, Software, Writing-original draft, Writing-review & editing.

All authors reviewed, revised, and approved the final version of the manuscript.

## Acknowledgments

**Zvi Yaari** acknowledges support and awards from the Israel Science Foundation (1914/23, 2755/23), Israel Cancer Research Fund (24-203-RCDA), Israel Cancer Association (20240054), Israel Innovation Authority (81134), Israel Ministry of Innovation, Science & Technology (MOST) (0007277), and Abisch-Frenkel Foundation (HUI25/001). **David Shaul** acknowledges support and awards from Teva’s BioInnovators Mentoring Program, the Entrepreneurial Postdoctoral Fellowship named after Shulamit Aloni. **David Shaul and Or Applebaum** acknowledge Dr. Yael Levi-Kalisman from the Center for Nanoscience and Nanotechnology, the Hebrew University, and Dr. Eduard Berenshtein, Core Research Facility, School of Medicine, the Hebrew University of Jerusalem, for assistance in preparing and imaging the cryo specimen; Dr. Ofra Moshel from the core facility of the School of Pharmacy at the Hebrew University of Jerusalem for assistance with sample measurement; Mariana Scherem from the Hebrew University Animal facility for their assistance with the *in vivo* animal experiments.

## Declaration of generative AI and AI-assisted technologies in the manuscript preparation process

During the preparation of this work, the authors used ChatGPT 5.5 to improve the text’s clarity, coherence, and linguistic quality. The authors reviewed and edited the output as needed and take full responsibility for the content of the published article.

---

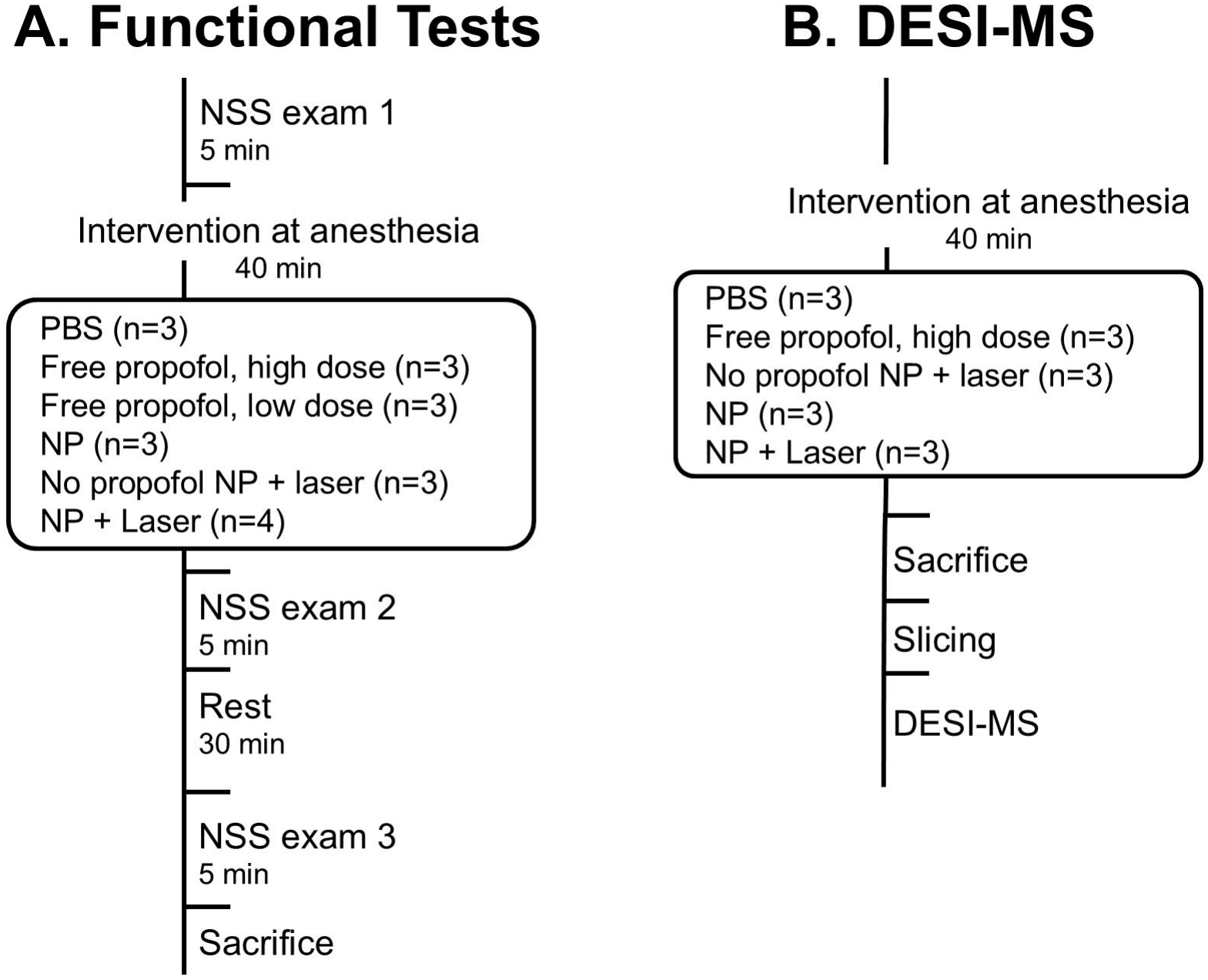

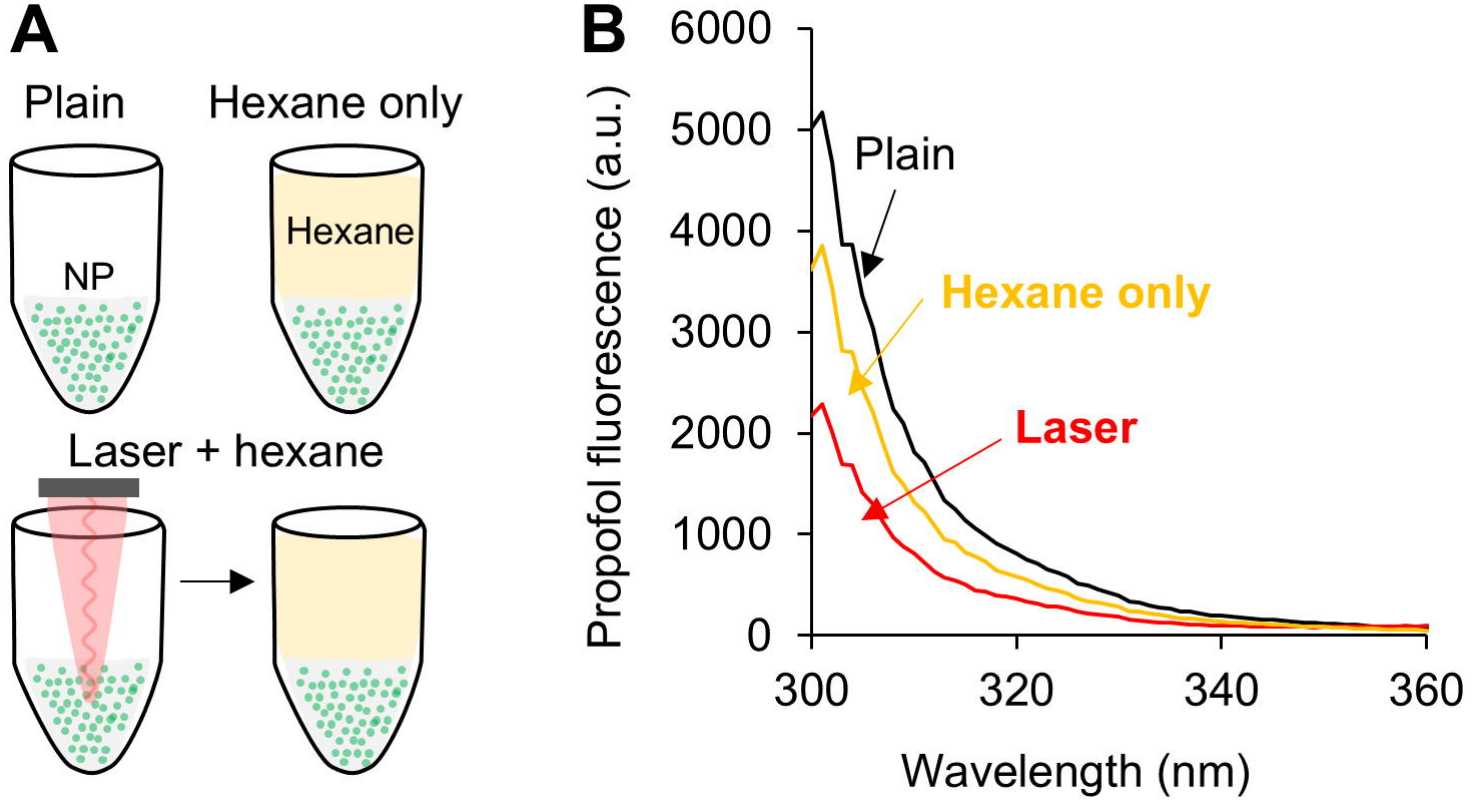

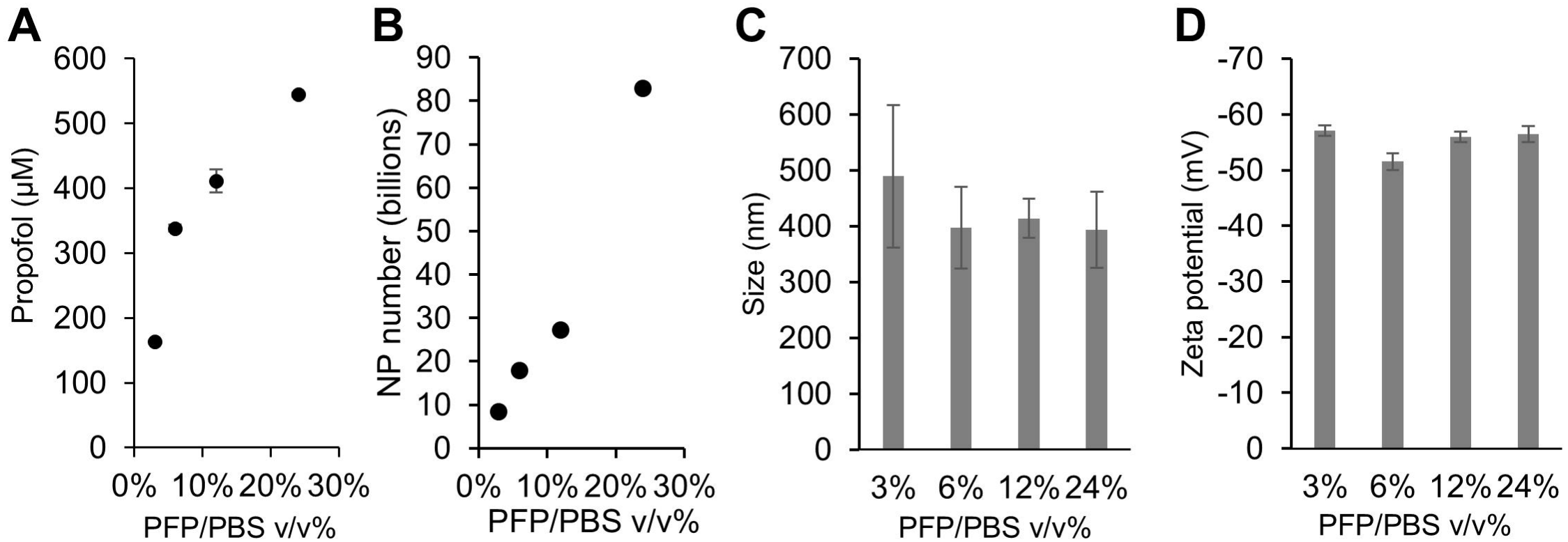

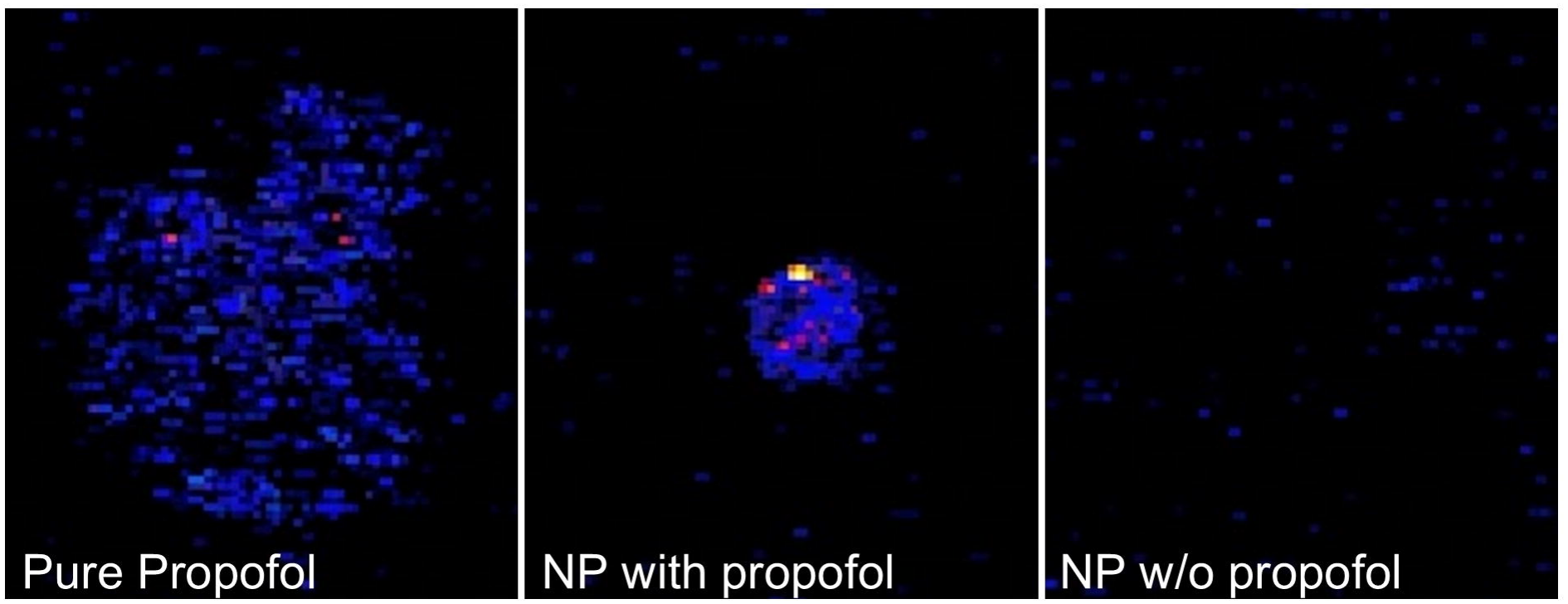

## References

[1] Global, regional, and national burden of disorders affecting the nervous system, 1990-2021: a systematic analysis for the Global Burden of Disease Study 2021, Lancet Neurol 23(4) (2024) 344–381.

[2] D. Wu, Q. Chen, X. Chen, F. Han, Z. Chen, Y. Wang, The blood-brain barrier: structure, regulation, and drug delivery, Signal Transduct Target Ther 8(1) (2023) 217.

[3] A.M. Cook, K.D. Mieure, R.D. Owen, A.B. Pesaturo, J. Hatton, Intracerebroventricular administration of drugs, Pharmacotherapy 29(7) (2009) 832–45.

[4] J.J. Lochhead, R.G. Thorne, Intranasal delivery of biologics to the central nervous system, Adv Drug Deliv Rev 64(7) (2012) 614–28.

[5] P. Mi, Stimuli-responsive nanocarriers for drug delivery, tumor imaging, therapy and theranostics, Theranostics 10(10) (2020) 4557–4588.

[6] S. Mura, J. Nicolas, P. Couvreur, Stimuli-responsive nanocarriers for drug delivery, Nat Mater 12(11) (2013) 991–1003.

[7] E. Goldman, A. Zinger, D. da Silva, Z. Yaari, A. Kajal, D. Vardi-Oknin, M. Goldfeder, J.E. Schroeder, J. Shainsky-Roitman, D. Hershkovitz, A. Schroeder, Nanoparticles target early-stage breast cancer metastasis in vivo, Nanotechnology 28(43) (2017) 43lt01.

[8] Z. Yaari, D. da Silva, A. Zinger, E. Goldman, A. Kajal, R. Tshuva, E. Barak, N. Dahan, D. Hershkovitz, M. Goldfeder, J.S. Roitman, A. Schroeder, Theranostic barcoded nanoparticles for personalized cancer medicine, Nat Commun 7 (2016) 13325.

[9] A. Zinger, L. Koren, O. Adir, M. Poley, M. Alyan, Z. Yaari, N. Noor, N. Krinsky, A. Simon, H. Gibori, M. Krayem, Y. Mumblat, S. Kasten, S. Ofir, E. Fridman, N. Milman, M.M. Lübtow, L. Liba, J. Shklover, …, A. Schroeder, Collagenase Nanoparticles Enhance the Penetration of Drugs into Pancreatic Tumors, ACS Nano 13(10) (2019) 11008–11021.

[10] G. Wang, N. Wang, X. Xia, M. Ismail, B. Shi, Clinical translation of nanomedicines for brain diseases: Current challenges and future directions, J Control Release 389 (2025) 114426.

[11] M.I. Teixeira, C.M. Lopes, M.H. Amaral, P.C. Costa, Navigating Neurotoxicity and Safety Assessment of Nanocarriers for Brain Delivery: Strategies and Insights, Acta Biomater 189 (2024) 25–56.

[12] V. Sagar, M. Nair, Near-infrared biophotonics-based nanodrug release systems and their potential application for neuro-disorders, Expert Opin Drug Deliv 15(2) (2018) 137–152.

[13] T.A. Henderson, L.D. Morries, Near-infrared photonic energy penetration: can infrared phototherapy effectively reach the human brain?, Neuropsychiatr Dis Treat 11 (2015) 2191–208.

[14] Perfluoropentane Product Description. https://parchem.com/chemical-supplier-distributor/perfluoropentane-041597. 2026).

[15] H.K. Makadia, S.J. Siegel, Poly Lactic-co-Glycolic Acid (PLGA) as Biodegradable Controlled Drug Delivery Carrier, Polymers (Basel) 3(3) (2011) 1377–1397.

[16] K. Knop, R. Hoogenboom, D. Fischer, U.S. Schubert, Poly(ethylene glycol) in drug delivery: pros and cons as well as potential alternatives, Angew Chem Int Ed Engl 49(36) (2010) 6288–308.

[17] S.C. Quay, A.J. Eisenfeld, Safety assessment of the use of perflenapent emulsion for contrast enhancement of echocardiography and diagnostic radiology ultrasound studies, Clin Cardiol 20(10 Suppl 1) (1997) I19–26.

[18] M.L. Robbin, A.J. Eisenfeld, Perflenapent emulsion: a US contrast agent for diagnostic radiology--multicenter, double-blind comparison with a placebo. EchoGen Contrast Ultrasound Study Group, Radiology 207(3) (1998) 717–22.

[19] A. Grayburn Paul, L. Weiss James, C. Hack Terrence, E. Klodas, S. Raichlen Joel, A. Vannan Manni, L. Klein Allan, W. Kitzman Dalane, G. Chrysant Steven, L. Cohen Jerald, D. Abrahamson, E. Foster, E. Perez Julio, P. Aurigemma Gerard, A. Panza Julio, H. Picard Michael, F. Byrd Benjamin, S. Segar Douglas, A. Jacobson Stuart, …, N. DeMaria Anthony, Phase III multicenter trial comparing the efficacy of 2% dodecafluoropentane emulsion (EchoGen) and sonicated 5% human albumin (Albunex) as ultrasound contrast agents in patients with suboptimal echocardiograms, JACC 32(1) (1998) 230–236.

[20] F. Alexis, E. Pridgen, L.K. Molnar, O.C. Farokhzad, Factors affecting the clearance and biodistribution of polymeric nanoparticles, Mol Pharm 5(4) (2008) 505–15.

[21] Y. Hu, R. Hoerle, M. Ehrich, C. Zhang, Engineering the lipid layer of lipid-PLGA hybrid nanoparticles for enhanced in vitro cellular uptake and improved stability, Acta Biomater 28 (2015) 149–159.

[22] L. Messer, A. Zoabi, R. Yakobi, H. Natsheh, E. Touitou, K. Margulis, Evaluation of nasal delivery systems of olanzapine by desorption electrospray ionization mass spectrometry imaging, International Journal of Pharmaceutics 650 (2024) 123664.

[23] T. Soudah, A. Zoabi, K. Margulis, Desorption electrospray ionization mass spectrometry imaging in discovery and development of novel therapies, Mass Spectrometry Reviews 42(2) (2023) 751–778.

[24] M.M. Sahinovic, M. Struys, A.R. Absalom, Clinical Pharmacokinetics and Pharmacodynamics of Propofol, Clin Pharmacokinet 57(12) (2018) 1539–1558.

[25] M.A. Miller, E.M. Sletten, Perfluorocarbons in Chemical Biology, Chembiochem 21(24) (2020) 3451–3462.

[26] L. Viitala, S. Pajari, T. Lajunen, L.S. Kontturi, T. Laaksonen, P. Kuosmanen, T. Viitala, A. Urtti, L. Murtomäki, Photothermally Triggered Lipid Bilayer Phase Transition and Drug Release from Gold Nanorod and Indocyanine Green Encapsulated Liposomes, Langmuir 32(18) (2016) 4554–63.

[27] S. Shrestha, B. Wang, P. Dutta, Nanoparticle processing: Understanding and controlling aggregation, Adv Colloid Interface Sci 279 (2020) 102162.

[28] P.A. Lapchak, P.D. Boitano, P.V. Butte, D.J. Fisher, T. Hölscher, E.J. Ley, M. Nuño, A.H. Voie, P.S. Rajput, Transcranial Near-Infrared Laser Transmission (NILT) Profiles (800 nm): Systematic Comparison in Four Common Research Species, PLoS One 10(6) (2015) e0127580.

[29] K. Purich, J.T. Dang, A. Poonja, W.Y.L. Sun, D. Bigam, D. Birch, S. Karmali, Intraoperative fluorescence imaging with indocyanine green in hepatic resection for malignancy: a systematic review and meta-analysis of diagnostic test accuracy studies, Surg Endosc 34(7) (2020) 2891–2903.

[30] M.A. Hall, J. Xi, C. Lor, S. Dai, R. Pearce, W.P. Dailey, R.G. Eckenhoff, m-Azipropofol (AziPm) a photoactive analogue of the intravenous general anesthetic propofol, J Med Chem 53(15) (2010) 5667–75.

[31] V. Elangovan, R. Kohen, E. Shohami, Neurological recovery from closed head injury is impaired in diabetic rats, J Neurotrauma 17(11) (2000) 1013–27.

[32] M. Dziadosz, The study and application of analyte adduct based ionisation of propofol in the analysis with liquid chromatography-tandem mass spectrometry, Journal of Chromatography B 1114-1115 (2019) 1–4

