## Supplemental Material for "Near-Infrared-Activated Nanoparticles for Spatially Controlled Brain Drug Delivery"


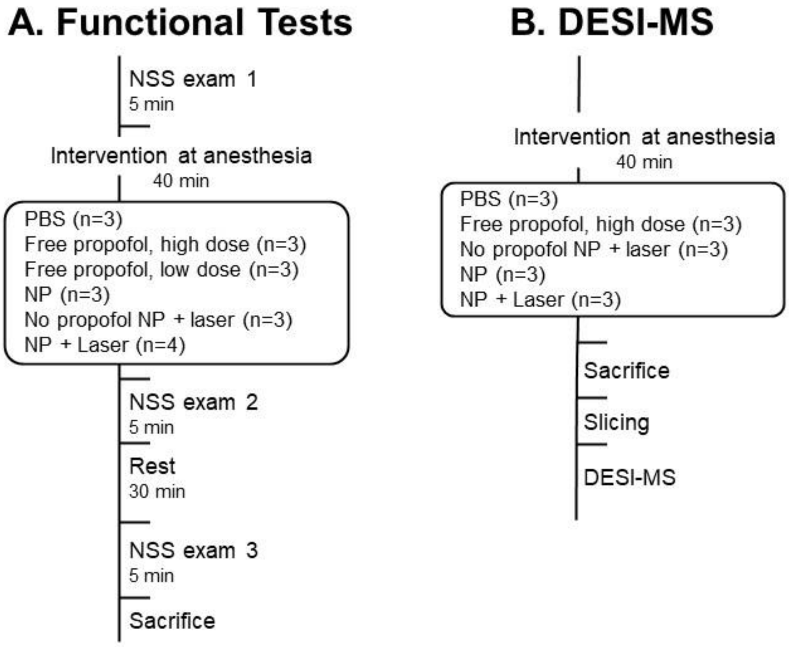

**Figure S1. Experimental workflow *in vivo*. (A)** Groups used to test the biological effect of treatments *in vivo* by measuring the Neurological Severity Score (NSS). Mice were assigned to PBS (n=3), free propofol high dose (n=3), free propofol low dose (n=3), NPs (NP) only (n=3), NP without propofol + laser (n=3), and NP + laser (n=4). **(B)** Groups used to evaluate drug release in brain slices *ex vivo* by DESI-MSI. Mice were assigned to PBS (n=1), free propofol high dose (n=1), NP without propofol + laser (n=1), NP only (n=1), and NP + laser (n=3). In all groups, 250 uL of solutions were injected, and the same laser irradiation regime (600 mW, 3 min) was applied (if stated). Abbreviations: NP, NPs; NSS, neurological severity score; PBS, phosphate-buffered saline.

### *1. Quantification of propofol release from nanoparticles*

To quantify laser-triggered drug release, we developed a hexane extraction assay that exploits differential partitioning of propofol. Due to its high logP of 3.79 24, propofol preferentially partitions into the organic hexane phase. In the plain condition, fluorescence was measured from the nanoparticle suspension without adding hexane, representing the total propofol signal originating from both nanoparticle-associated and freely dissolved drug. When hexane was added, free propofol partitioned into the hexane phase, leaving only nanoparticle-retained drug in the suspension. The difference between the plain and hexane signals, therefore, reflects the fraction of propofol present outside the nanoparticles. Following NIR laser irradiation, the signal decreased further, indicating the release of propofol from the nanoparticles. These results demonstrate laser-induced drug release from nanoparticles.

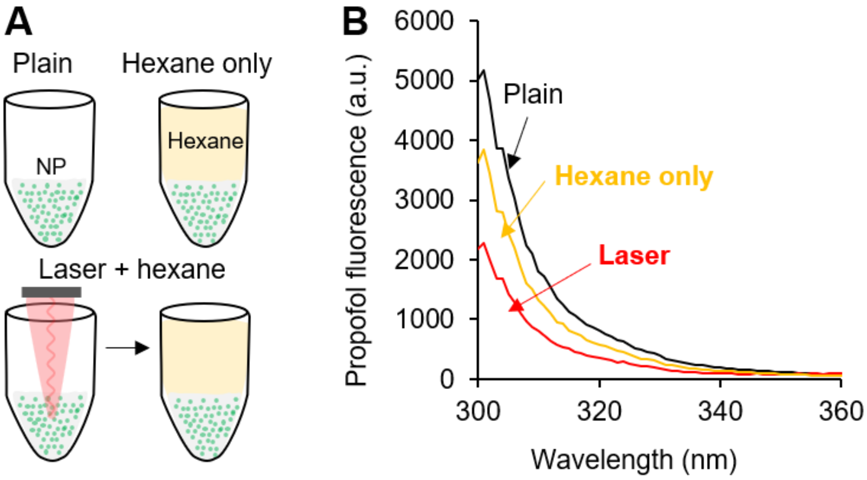

**Figure S2. Illustration of *in vitro* propofol release from the nanoparticles by NIR laser**. **(A)** Schematic illustration of the assay. Nanoparticle suspensions were placed in 1.5 ml tubes. In the plain condition, fluorescence was measured directly from the nanoparticle suspension and represents the total amount of propofol (encapsulated + free). In the hexane condition, hexane was added to extract free propofol, leaving only nanoparticle-retained drug in the suspension. In the laser condition, samples were irradiated with an NIR laser, and the released propofol was extracted with hexane. **(B)** Fluorescence signal measured under the three conditions in A. Measurements were performed with a plate reader, using fluorescence from propofol in 50 µL samples, as described in the Methods.

### *2. Effect of PFP partial volume on the nanoparticle’s properties*

We wanted to assess the effect of variable PFP concentration on various properties of the NPs. We prepared NPs using the same formulation protocol while systematically varying the perfluoropentane (PFP) partial volume fraction in the particles at 3%, 6%, 12%, and 24% relative to the PBS volume.

We have noted that increasing PFP volume led to increased drug content in the NPs solution. NanoSight-based measurements demonstrated that increasing PFP volume led to a marked increase in the total number of NPs, while the size and zeta potential remained largely unchanged. This indicates that increasing PFP in the formulation enhances nanoparticle formation efficiency (higher particle yield), leading to more particles and, consequently, a higher total amount of propofol recovered, without major changes in particle size or surface charge. Practically, this means the PFP partial volume is a tunable parameter that can increase batch-level dose, mainly via particle count.

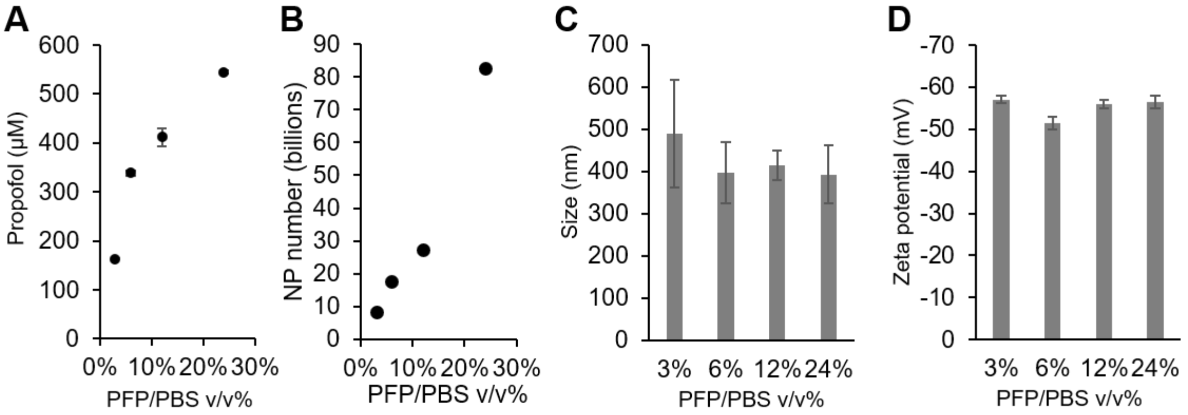


**Figure S3. Effect of PFP partial volume on the nanoparticles' properties**. We measured various parameters of the NPs as a function of PFP/PBS (v/v%), whereas **(A)** is the total propofol content (µM), **(B)** is the total nanoparticle number (billions) quantified by NanoSight nanoparticle tracking analysis, **(C)** is the hydrodynamic diameter (nm) measured by DLS, and **(D)** is the zeta potential in mV. Data are shown as mean ± SD.

### *3. DESI-MSI of standard sample, empty, and propofol loaded NP’s*

The DESI-MSI analysis detected propofol by monitoring the specific MRM transition of the targeted propofol adduct (parent m/z 367 to daughter m/z 177). As demonstrated in Figure S4, a distinct signal was detected in both the high-purity propofol standard (600 µM dissolved in anhydrous ethanol) and the propofol-loaded nanoparticles (NP with propofol). Crucially, this signal was entirely absent in the empty nanoparticle controls (NP w/o propofol). This lack of background interference confirms that the selected adduct transition is highly specific to propofol, validating its use as a reliable marker for the spatial identification and quantification of the drug throughout our analyses, independent of the nanoparticle carrier matrix.

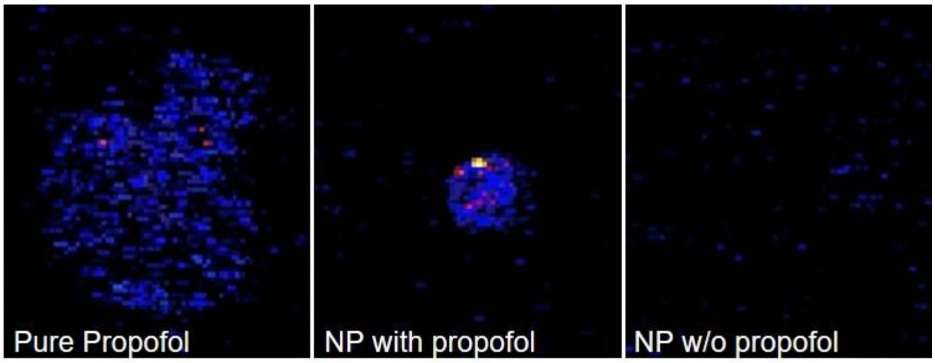


**Figure S4. DESI-MSI validation of specific propofol detection.** Representative images show the spatial distribution of the propofol adduct (parent m/z 367, daughter m/z 177) across different sample spots. From left to right: Pure propofol standard (98% dissolved in anhydrous ethanol), propofol-loaded nanoparticles (NPs with propofol), and an empty nanoparticle control (NP w/o propofol).

| Category | Task | Description | Anasthesia only | Free drug- 1/80 dose | Free drug - full dose | NP no drug + laser | NP | NP + Laser |
|---|---|---|---|---|---|---|---|---|
| Basic Motor Sensor | Exit | Exiting a 20cm-diameter circle within 1 min | 0.00 | 1.00 | 1.00 | 0.33 | 0.33 | 0.75 |
| | Hemiplegia | Holding onto forceps | 0.00 | 0.00 | 1.00 | 0.00 | 0.00 | 1.00 |
| | straight | Motor coordination with hanging onto a stick | 0.00 | 0.00 | 1.00 | 0.00 | 0.00 | 1.00 |
| | startle | Bouncing to loud clap 10 cm above head | 0.00 | 0.00 | 0.67 | 0.00 | 0.00 | 0.00 |
| | seeking | Exploration of new environment | 0.00 | 0.00 | 1.00 | 0.00 | 0.00 | 0.00 |
| Placing reflex | Lt forelimb | Grabbing reflection when touching the ground in listed arm | 0.00 | 0.00 | 1.00 | 0.00 | 0.00 | 0.50 |
| | Rt forelimb | | 0.00 | 0.00 | 1.00 | 0.00 | 0.00 | 0.00 |
| | Lt hindlimb | | 0.00 | 0.00 | 1.00 | 0.00 | 0.00 | 0.75 |
| | Rt hindlimb | | 0.00 | 0.00 | 1.00 | 0.00 | 0.00 | 0.00 |
| Beam balancing | 20sec | Motor coordination with balancing on a 0.5cm wide bean for following time | 0.00 | 0.00 | 1.00 | 0.00 | 0.00 | 1.00 |
| | 40sec | | 0.00 | 0.00 | 1.00 | 0.00 | 0.00 | 1.00 |
| | >60 sec | | 0.00 | 0.00 | 1.00 | 0.00 | 0.00 | 1.00 |
| Beam walk | 0.5cm | Walking over following width bean within 1 min | 0.00 | 0.00 | 1.00 | 0.00 | 0.00 | 0.75 |
| | 1cm | | 0.00 | 0.00 | 1.00 | 0.00 | 0.00 | 1.00 |
| | 2.5cm | | 0.00 | 0.00 | 1.00 | 0.00 | 0.00 | 1.00 |
| Sum | | | 0.00 | 0.33 | 14.67 | 0.33 | 0.33 | 9.75 |

**Table S1.** Neurological Severity Score (NSS) in each experimental group. Values are provided as means for each group: anesthesia only = no injection (n=3), free propofol injection at high dose (n=3), free propofol injection at low dose (n=3), injection of NPs (NP) without propofol + laser (n=3), injection of NP without laser (n=3), and injection of NP + laser.
